# Visual microhabitat verification resolves ecological bias in automated plant georeferencing

**DOI:** 10.64898/2026.11.30.769817

**Authors:** Jian He, Jingjing Chen, Jiamin Xiao, Lei Xie

## Abstract

Herbaria hold nearly 400 million plant specimens, yet over half lack coordinates. Existing automated tools, from gazetteer matchers and rule-based cleaners to text-only large language models (LLMs), lack real land-cover or topographic context and frequently misplace wild plants onto towns, roads, cropland, water or valley floors. We developed HabGeo to emulate manual visual georeferencing. Within a label’s constrained search area, a vision-language model (Gemini 4 or open-weight Qwen3-VL) examines paired satellite and contour maps, excludes infrastructure, relocates coordinates to matching wild microhabitats and withholds unresolvable labels. Across 5,000 global specimens and coarse labels for 13 specialists, HabGeo matched manual horizontal accuracy while cutting wild non-habitat placement to ≤ 2.3% (text-only LLMs: 6.9%–36.6%) and lowering elevation warming bias to ≤ 0.3 °C. Once propagated into downstream MaxEnt models across five endemics, these modest coordinate gains proved consequential: HabGeo removed 97% of ecologically unreachable predicted suitability (and 99.6% of false valley suitability within published elevation bands), improving overlap and spillover agreement with independent field GPS models. By integrating satellite imagery and topographic contour verification into automated georeferencing, HabGeo anchors plant collections to realistic wild microhabitats at minimal cost. This improves downstream species distribution modelling, biogeographic inference and conservation planning.

## Introduction

Herbaria hold nearly 400 million plant specimens that support taxonomic, biogeographic, evolutionary and conservation research through aggregators such as the Global Biodiversity Information Facility (GBIF) (Heberling *et al*., 2019; Davis, 2023). Yet over half of digitized sheets still lack coordinates or carry coarse spatial uncertainty because they were collected before satellite navigation became routine (Meyer *et al*., 2016; Daru *et al*., 2018; Marcer *et al*., 2022; Davis, 2023). Trained curators take several minutes per sheet to match locality text against gazetteers, topographic sheets and aerial photographs under point-radius protocols, so manual workflows alone cannot clear tens of millions of unmapped specimens (Wieczorek *et al*., 2004; Chapman & Wieczorek, 2020; Marcer *et al*., 2024; Xie *et al*., 2025).

Existing automated tools miss local habitat context. Gazetteer-based tools and natural-language parsers such as BioGeomancer and GEOLocate assign coordinates from administrative or place-name centres and textual offsets (Guralnick *et al*., 2006; Rios & Bart, 2010; van Erp *et al*., 2015). Because towns and road junctions cluster on valley floors, locality centres pull mountain collections downslope into warmer, settled valleys and distort climatic inferences (Park & Davis, 2017; Marcer *et al*., 2022). Rule-based coordinate cleaners such as CoordinateCleaner flag gross database errors (Maldonado *et al*., 2015; Zizka *et al*., 2019), but filtering records by coordinate-uncertainty thresholds discards precisely the coarse entries that correction could rescue (Miok & Pârvulescu, 2026). Even recent deterministic rule-based pipelines such as GeoMend that correct suspect points and assign calibrated uncertainty radii from gazetteers and road networks (Raiho *et al*., 2026), or post-hoc flora elevation filters, cannot observe real surface cover and cannot tell a vertical limestone cliff from a paved canyon road at the same elevation. More recently, text-only large language models (LLMs) have accelerated coordinate estimation from detailed locality notes (Xie *et al*., 2025), with specialized tools addressing relative offsets, non-gazetteered local names and museum batch workflows (Fernando *et al*., 2026a,b; Hollister & Price, 2026; Masis & O’Connor, 2026), while multimodal pipelines read cartographic base maps to parse road relations (Wijegunarathna *et al*., 2025, 2026). Across all these automated approaches (gazetteer centroids, rule-based correctors, text-only LLMs and cartographic-map parsers), small horizontal error still does not guarantee ecological validity, because none observes real vegetation cover alongside fine-scale microtopography. In dissected mountains or human-modified regions, a 2–5-km offset often spans > 1,500 m in elevation and ∼10 °C in mean annual temperature (Lembrechts *et al*., 2019). As a result, cliff, alpine scree or forest records often land on rooftops, highways, cropland or valley floors and bias downstream distribution models (Maldonado *et al*., 2015; Marcer *et al*., 2022).

During manual georeferencing, botanists do not infer coordinates from locality text alone; they jointly inspect satellite imagery and topographic contour maps to locate suitable microhabitats within the stated geographic area. Historically, automating this visual check was impossible because machines lacked general-purpose scene comprehension across diverse landscapes. Rapid advances in multimodal vision-language models (VLMs) have changed that premise: frontier VLMs now interpret high-resolution satellite imagery, land-cover types and spatial context with strong performance across diverse remote-sensing land-cover and scene-understanding benchmarks (Li *et al*., 2024; Bai *et al*., 2025; Hu *et al*., 2025; Weng *et al*., 2025). Yet a general-purpose VLM cannot directly query global elevation grids or search an entire county against botanical habitat rules on its own. To apply these visual capabilities to biodiversity collections, we developed HabGeo (Fig. 1a–c). Starting from the geographic region or landmark recorded on a specimen label, HabGeo delineates candidate terrain windows, renders paired satellite imagery and contour maps, and passes both layers to a VLM (commercial Gemini 4 or open-weight Qwen3-VL; Bai *et al*., 2025). Guided by ecological criteria, the model excludes settlements, roads and cropland, relocates coordinates to matching wild microhabitats and leaves overly vague labels unassigned. We evaluated HabGeo across 5,000 global plant specimens (Xie *et al*., 2025), 773 masked county and mountain labels from 13 habitat specialists on six continents, and 200 fine-scale MaxEnt species distribution models (Phillips *et al*., 2006; Valavi *et al*., 2022) across five narrow-habitat plants on four continents.

**Fig 1.**
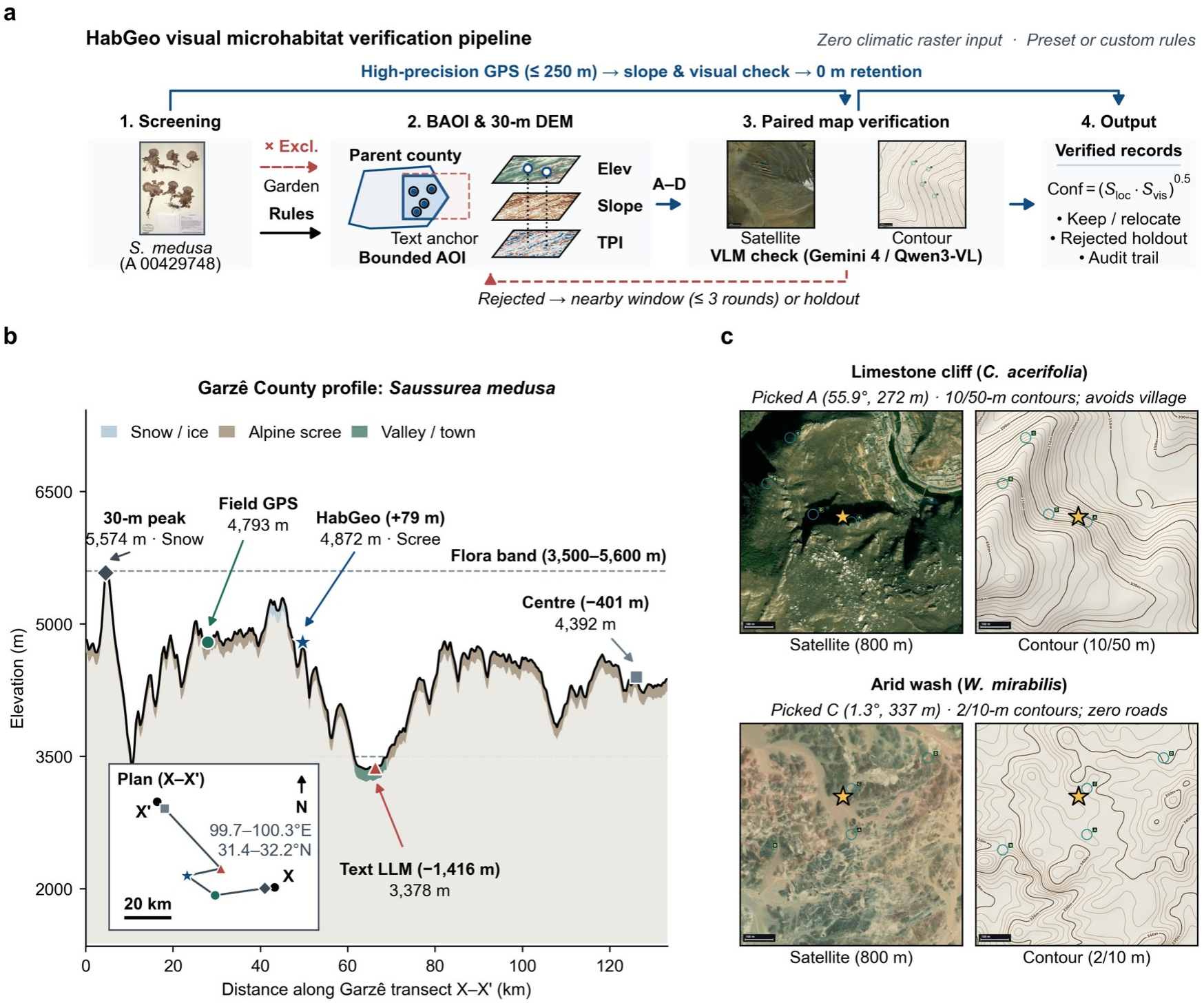
Vision-guided georeferencing workflow and microhabitat map inspection. **(a)** Overview of the four-stage HabGeo pipeline. Specimen tables are first screened to remove cultivated plants and privacy-masked records; high-precision field GPS records (≤ 250 m) pass through 30-m slope and visual map checks before 0-m retention (upper blue path), whereas unmapped or coarse records are constrained within the parent county boundary and prioritized using elevation, slope and topographic position index (TPI) layers. A vision-language model (VLM) then inspects paired optical satellite and hillshade contour maps (retrying nearby terrain windows along the lower dashed arrow if candidates fail, or withholding unresolvable labels) before outputting calibrated confidence scores. **(b)** Elevation cross-section (sampled on a 270-m terrain profile with a plan-view inset showing coordinates, 20-km scale bar and north arrow) across Garzê County transect X–X’ for the alpine scree specialist *Saussurea medusa*, showing published flora elevation bounds (dashed horizontal lines) and land-cover zones (snow/ice, alpine scree, valley/town). All five benchmark points snap directly onto the transect profile while annotations cite 30-m DEM elevation: locality centres (4,392 m, −401 m) and text-only LLMs (3,378 m, −1,416 m) pull coordinates down into settled valleys, whereas vision-free 30-m terrain peak selection drifts onto snow/ice (5,574 m, WorldCover 70; visually excluded); HabGeo places the record back on alpine scree at 4,872 m (+79 m from verified field GPS at 4,793 m; horizontal GPS distance 21.8 versus 24.5 km for text LLM). **(c)** Paired 1:1 optical satellite and adaptive contour maps (800 m × 800 m windows; yellow stars offset just outside selected candidate circles so centres remain unobstructed): vertical limestone cliffs (*Clematis acerifolia*; 10/50-m contour interval; picked A at 55.9°, 272 m, avoiding the valley village) and braided ephemeral desert washes (*Welwitschia mirabilis*; fine 2/10-m contour interval; picked C at 1.3°, 337 m, with zero roads).

## Materials and Methods

### Overview of the HabGeo workflow

HabGeo formalizes manual visual georeferencing into a four-stage automated pipeline (Fig. 1a): (1) screening non-wild records, triaging field-measured GPS points against records requiring localization, and assigning ecological criteria; (2) delineating the label’s geographic search area and isolating local microtopographic candidate windows; (3) rendering paired optical satellite imagery and contour maps for joint evaluation by a vision-language model (VLM); and (4) assigning a calibrated confidence score to each accepted record. Throughout this workflow, HabGeo relies solely on administrative boundaries, named landmarks, global elevation tiles and optical satellite imagery, without reading climatic grids. The four implementation stages and three empirical validation benchmarks are detailed below.

### Stage 1: Specimen screening, triage and habitat criteria

Before any spatial search, HabGeo filters out non-wild records and separates collections that require coordinate assignment from high-precision field GPS records needing only on-site verification. Using Darwin Core metadata fields (basisOfRecord, establishmentMeans, degreeOfEstablishment, locality and occurrenceRemarks), the pipeline excludes cultivated occurrences from botanical gardens, greenhouses, nurseries, university campuses or ornamental plantings, as well as records whose coordinates have been intentionally obscured for conservation privacy (informationWithheld or dataGeneralizations). Duplicate sheets sharing identical locality descriptions and coordinates are evaluated once. When a wild specimen already carries in-range coordinates with stated uncertainty ≤ 250 m (or at least four non-zero decimal places, corresponding to ∼11-m precision when uncertainty metadata are absent), HabGeo inspects that exact coordinate directly on-site: if the point satisfies the species’ elevation and minimum-slope bounds (for example, slope ≥ 20° for cliff obligates so roadside photographs taken from valley floors below cliffs are intercepted) and passes visual map verification, the original field GPS coordinates are retained unchanged. Only unmapped records, coarse points (> 250 m) or coordinates that fail on-site inspection proceed to relocation.

To accommodate projects ranging from multi-species museum digitization to single-taxon conservation assessments, HabGeo defines suitable wild microhabitats using a three-tier hierarchy of ecological rules. At the general tier for mixed-species batches, label-stated elevation limits are paired with universal exclusion of buildings, roads, cropland, plantations, quarries and permanent water. At the specialist tier, published regional flora elevation limits are combined with one of five microtopographic landform presets (steep cliff/gorge, alpine scree/ridge, incised stream ravine, arid ephemeral wash, or subalpine cirque/montane slope; Supporting Information Fig. S1a). At the custom tier, researchers specify taxon-specific elevation, slope and visual interpretation rules derived from field expertise.

### Stage 2: Search area delineation and terrain candidate generation

For records requiring localization or relocation, HabGeo first converts textual locality descriptions into a spatially bounded area of interest (*B*_AOI_). Administrative units and sub-county landmarks are geocoded through OpenStreetMap Nominatim, falling back to the ArcGIS World Geocoder when needed. When a label states a compass offset of distance *d* and azimuth *θ* from a named reference anchor (*φ*_0_, *λ*_0_), HabGeo projects the offset point on a sphere of radius *R* = 6,371.0 km:

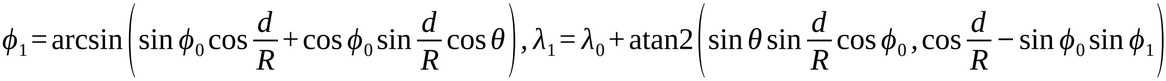

When both a parent county polygon *B*_parent_ and a finer sub-locality bounding box *B*_sub_ are resolved, *B*_AOI_ is constrained to their intersection *B*_sub_ ∩ *B*_parent_; if *B*_sub_ falls > 130 km outside the county boundary, HabGeo discards the mismatched sub-locality and reverts to *B*_parent_ so homonymous villages or distant peaks cannot pull coordinates out of bounds.

Within the bounded *B*_AOI_, HabGeo uses terrain analysis to focus candidate search on the most ecologically plausible microhabitats rather than passing an entire county to the vision model. Across *B*_AOI_, the pipeline reads 1-arcsecond (∼30-m) Copernicus GLO-30 elevation tiles (Guth & Geoffroy, 2021), resamples elevation *E*(*x, y*) by bilinear interpolation, and computes local slope *S*(*x, y*) and topographic position index 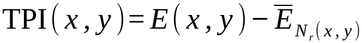, defined as local elevation minus the mean elevation of its surrounding neighbourhood (TPI > 0 on ridges and cliff brows; TPI < 0 in incised ravines, cirques and washes). Wherever valid elevations exist locally, cells outside the permitted [*E*_min_, *E*_max_] band are masked out, and remaining cells are ranked by continuous landform priority equations for each preset (equations (3)–(7) in Supporting Information Notes S1). Search narrows hierarchically to the top-ranked 800 m × 800 m focus windows, from which up to four spatially distinct candidate points (A–D) are selected greedily from highest to lowest terrain score while enforcing ≥ 120 m spacing (non-maximum suppression) so candidates do not cluster on a single outcrop.

### Stage 3: Paired map rendering, visual verification and confidence scoring

To provide the VLM with the same joint vegetation and terrain context used during manual georeferencing, HabGeo renders two co-registered 1,024 × 1,024-pixel maps (∼0.78 m per pixel; Fig. 1a,c and Fig. S1b–f) for each 800 m × 800 m focus window. The first image is true-colour Esri World Imagery showing vegetation cover and human infrastructure, and the second is a multidirectional hillshade overlaid with contour lines generated from the same elevation grid. Contour intervals adapt automatically to local vertical relief: 20/100 m where relief exceeds 600 m, 10/50 m for 60–600 m relief (such as limestone cliffs), 2/10 m for 22–60 m relief (such as gentle desert washes), and 1/5 m at or below 22 m relief (Fig. S1b). Candidates A–D are overlaid as thin cyan open circles so surface pixels at each candidate centre remain unobstructed.

Once rendered, a VLM inspects both maps alongside the verbatim label text, candidate terrain metrics and habitat rules at temperature = 0 (to reduce output stochasticity) to select the most suitable wild coordinate or withhold unresolvable records, after which every accepted record receives a calibrated confidence score. Both commercial Gemini 4 (gemini-4-neon-low) and open-weight Qwen3-VL (Qwen3-VL-235B; Bai *et al*., 2025) were evaluated under identical prompts, with all benchmark API queries executed between 22 and 27 November 2026. Complete prompt templates are provided in Supporting Information Notes S1, and all raw model outputs are archived with the open-source code. When remote Copernicus DEM tile requests occasionally encountered transient rate limits, affected windows rendered blank contours (4.5% of cached Stage 1 and 13.6% of cached Stage 3 windows; Notes S1), in which case the VLM still evaluated the 1,024 × 1,024 optical satellite plate alongside candidate terrain tables, and the distributed open-source package supports local DEM tile caching to prevent throttling. If all four candidates fall on artificial surfaces, cropland, open water or incompatible landforms, the model outputs NONE and automatically advances to alternate geocoded anchors or adjacent high-scoring terrain windows for up to three search rounds; labels yielding no visually verified habitat after three rounds remain unassigned (a visual rejection mechanism that withholds coordinates rather than guessing on vague labels). Across our cross-benchmark calibration, each accepted coordinate receives a continuous composite confidence score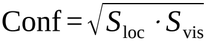, combining spatial locality precision *S*_loc_=(1+ *L* / 10) ^−1^ (where *L* is the geographic search radius or window span in km) with search directness *S*_vis_ = 1−(r−1)/ 3 across visual verification rounds r∈{1,2,3} (rejected labels receive Conf = 0; alternative discrete locality tiers for package exports are documented in Notes S1).

### Validation design and benchmarks

To evaluate HabGeo comprehensively across taxonomic breadth, spatial uncertainty and ecological inference, we conducted three complementary benchmarks mirroring the three subsections of the Results.

First, to test general accuracy, land-cover fidelity and computational efficiency across diverse floras and label styles, we benchmarked HabGeo on the global 5,000-specimen vascular plant dataset of Xie *et al*. (2025) spanning six continents (3,621 labels > 8 words; 1,379 ≤ 8 words) after masking original coordinates. Beyond 95% trimmed median horizontal error (following Xie *et al*., 2025, to prevent extreme geocoding outliers from skewing comparisons), we evaluated ecological placement by extracting 30-m Copernicus elevation, CHELSA v2.1 (Karger *et al*., 2017) mean annual temperature and precipitation, and 10-m ESA WorldCover v200 (Zanaga *et al*., 2022) land cover (an independent global product distinct from the Esri optical imagery inspected by HabGeo) to compute non-habitat placement (built-up, cropland or open water) across wild terrestrial sheets (*n* = 3,180), natural woody hits across forest sheets (*n* = 468), and a standardized composite ecological error norm (Notes S1). Baselines comprised GEOLocate, locality centres, text-only LLMs (Gemini 4, ChatGPT-4o, DeepSeek-V3 and Qwen3-VL), and two vision-free controls inside the same 800 m × 800 m window (using the geocoded anchor alone or a uniform random point) to test whether merely shifting away from town centres explains habitat gains. Wall-clock speed and API cost were quantified on the 100-specimen curator-timed subset of Xie *et al*. (2025), including reasoning models OpenAI o1-preview and DeepSeek-R1.

Second, to quantify valley-floor bias on historical labels lacking fine coordinates and isolate the causal contribution of visual map inspection, we assembled 1,023 verified field GPS occurrences across 13 habitat-specialist plants on six continents (species list and sample sizes in Supporting Information Table S1) and masked coordinates into two coarse tiers after deduplicating identical locality strings so repeated place names were not double-counted in statistical tests: county-only ([country, state/province, county], *n* = 190 unique tasks) and broad-locality (retaining a mountain massif, reserve or settlement without trail details, *n* = 583 unique tasks; 773 tasks total, while signed elevation bias was summarized across all 1,023 field occurrences). In addition to locality centres, GEOLocate and bare text-only LLMs, three controlled ablations held habitat text or terrain constraints constant without imagery: text-only Gemini 4 and Qwen3-VL given identical flora elevation and habitat rules, random sampling inside the flora elevation band (elevation-band random without imagery), and selecting the highest-scoring elevation cell without imagery (30-m terrain peak selection; Notes S1). Paired continuous errors were evaluated with two-sided Wilcoxon signed-rank tests, binary proportions with exact two-sided McNemar’s tests (Holm–Bonferroni adjusted), and accepted versus rejected errors with two-sided Mann–Whitney *U*-tests. Non-parametric 95% confidence intervals (CIs) for proportions, paired differences and medians were estimated from 10,000 bootstrap resamples, with exact *P* values reported in the Supporting Information tables.

Third, to evaluate how upstream georeferencing errors propagate into downstream habitat suitability models, we retrieved all 4,729 public GBIF records for five narrow-habitat plants across four continents: *Saussurea medusa* Maxim. (Qinghai–Tibet alpine scree, 270-m grid), *Physoplexis comosa* (L.) Schur (Southern Alps dolomite cliffs, 90-m grid), *Clematis acerifolia* Maxim. (Taihang limestone cliffs, 60-m grid), *Welwitschia mirabilis* Hook.f. (Namib Desert washes, 180-m grid) and *Nothofagus gunnii* (Hook.f.) Oerst. (Tasmanian subalpine cirques, 60-m grid; 15.4%–39.8% lacking coordinates; Supporting Information Table S2). To prevent spatial data leakage between training archives and evaluation points, any GBIF record matching or lying within 50 m of our 211 independent field GPS reference points was excluded prior to processing; 4,253 archive records remained. Using four CHELSA v2.1 bioclimatic layers (Karger *et al*., 2017) plus 30-m elevation, slope and TPI in MaxEnt v3.4.4 (Phillips *et al*., 2006; Valavi *et al*., 2022) (removeduplicates=true, cloglog output), we fitted 50 primary models spanning 10 treatments per species (raw GBIF, CoordinateCleaner (Zizka *et al*., 2019), CoordinateCleaner plus flora elevation bounds (Tutin *et al*., 1976; George, 1989; Wu *et al*., 2001–2011; Coates Palgrave, 2002), text-only Gemini 4 and Qwen3-VL with habitat rules, screening-only HabGeo controls, full HabGeo with Gemini 4 and Qwen3-VL, and independent field GPS points) alongside 150 equal-sample-size rarefied models (6 core treatments × 5 species × 5 random draws downsampled to common minimum cell counts of 19–487; Notes S1) to verify that habitat contractions were not artefacts of sample-size differences across treatments. Model performance was quantified by predicted suitable area (≥ 0.5) spilling into flora-defined unreachable zones (Tutin *et al*., 1976; George, 1989; Wu *et al*., 2001–2011; Coates Palgrave, 2002; out-of-range elevations, valley slopes < 20° for cliff obligates, and > 200 mm precipitation or > 12° rocky slopes for *W. mirabilis*), false suitable area strictly inside the flora elevation band, Schoener’s *D*, core-habitat intersection-over-union (IoU), external hold-out AUC (all 211 field GPS points and spatially separated points ≥ 1 km from training cells) and the continuous Boyce index (Hirzel *et al*., 2006).

## Results

### Higher habitat accuracy across 5,000 global specimens

Across a global 5,000-specimen benchmark (Xie *et al*., 2025), HabGeo preserved high horizontal accuracy while eliminating most of the urban, agricultural and water placement errors common across gazetteer tools and text-only LLMs (Fig. 2a,b; Supporting Information Fig. S2a–c and Table S3). HabGeo (Gemini 4) achieved a median horizontal error of 3.3 km, which matched the strongest text-only model (Gemini 4, 3.1 km) and outperformed all other gazetteer and text-only baselines (9.7–35.6 km). It also attained the lowest median elevation error across all methods (51 m; Table S3). Across the 3,180 wild terrestrial specimens (where raw GPS coordinates already carried 5.4% non-habitat background—3.4% built-up, 1.3% cropland and 0.7% water/no-data), HabGeo (Gemini 4) cut wild non-habitat placement to 2.3% (95% CI 1.8%–2.8%; 0.4% built-up urban), compared with 6.9% (6.0%–7.8%; paired reduction 4.6 percentage points [pp], 95% CI 3.8–5.5 pp) to 20.0% (18.7%–21.5%) across text-only LLMs and 18.8% (17.5%–20.2%) for GEOLocate (McNemar *P* < 0.001 versus every baseline; exact *P* values in Table S3). In a specimen-by-specimen paired comparison with text-only Gemini 4, both methods agreed on nearly all sheets; among discordant wild records, HabGeo rescued 174 specimens misplaced onto human-modified cover back into natural vegetation (exemplified by a Peruvian *Miconia* sheet relocated from town WorldCover 50 into cloud forest WorldCover 10) versus only 27 shifts in the opposite direction, a more than sixfold net gain (Fig. 2a). Across forest specimens (*n* = 468), it likewise raised natural woody-cover hits to 88.7% (95% CI 85.7%–91.5%), well above text-only Gemini 4 (79.5%, 75.9%–83.1%; paired gain +9.2 pp, 95% CI +5.1 to +13.2 pp) and all other baselines (55.8%–79.5%, *P* < 0.001; Fig. 2b).

**Fig 2.**
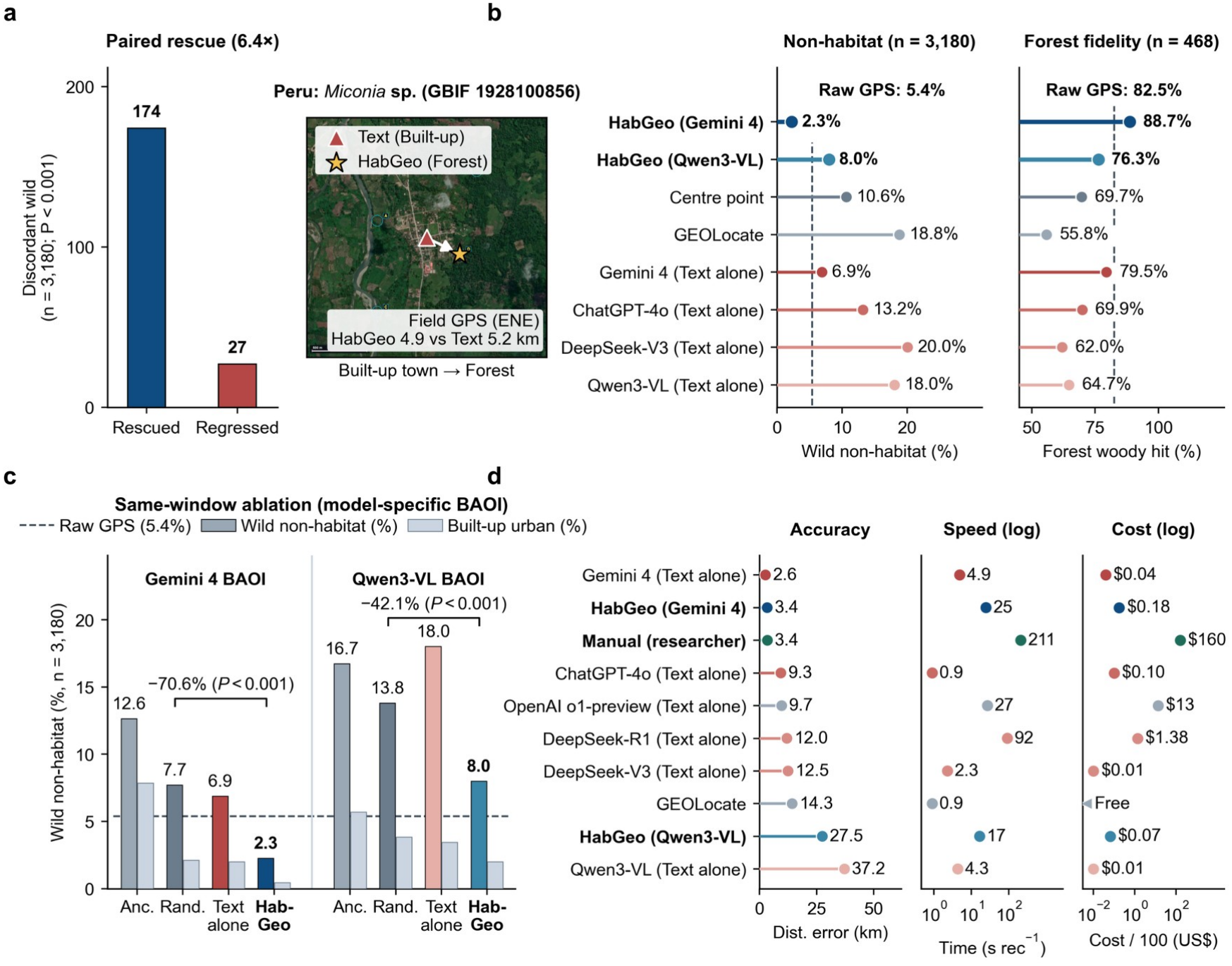
Global benchmark of habitat placement accuracy, visual controls and runtime across 5,000 plant specimens. **(a)** Paired McNemar outcome among wild terrestrial specimens (n = 3,180; 174 rescued into natural habitat versus 27 regressed) and a representative Peruvian *Miconia* sp. rescue (GBIF 1928100856) relocated from built-up town (WorldCover 50, red triangle) to forest (WorldCover 10, yellow star; field GPS lies 4.9 km ENE of HabGeo versus 5.2 km from Text alone). **(b)** Wild non-habitat placement (left, lower is better) and natural woody-cover hits on forest sheets (right, higher is better); dashed vertical lines mark raw herbarium coordinates (5.4% non-habitat; 82.5% forest woody hit). **(c)** Same-window ablation inside each model-specific bounded AOI testing whether visual map reading drives non-habitat error reduction relative to Text alone and vision-free window anchors/random points for Gemini 4 (left: 12.6% → 7.7% → 6.9% → 2.3%) and Qwen3-VL (right: 16.7% → 13.8% → 18.0% → 8.0%). Darker bars represent total wild non-habitat placement (built-up, cropland and water) and lighter bars represent built-up urban placement alone (*P* < 0.001, exact two-sided McNemar’s test). **(d)** Three-column comparison of horizontal distance error (km), per-record runtime (s rec^−1^) and cost per 100 specimens (US$) on the 100-specimen manual-timing subset.

To rule out the possibility that non-habitat placement dropped merely because shifting coordinates away from town centres inside an 800 m × 800 m window avoids buildings by chance, we compared HabGeo against two vision-free controls inside each model’s bounded search window (Fig. 2c). Using the geocoded window centre alone or picking a uniform random point inside Gemini 4’s window still left 12.6% (95% CI 11.5%–13.8%) and 7.7% (6.8%–8.7%) of wild specimens on non-habitat land cover, respectively; adding visual inspection of paired satellite and contour maps cut wild non-habitat misplacement further to 2.3% (paired reductions 10.4 pp [9.3–11.5 pp] and 5.4 pp [4.6–6.4 pp], respectively; *P* < 0.001). Applying the same visual workflow to open-weight Qwen3-VL within its own bounded window more than halved wild non-habitat placement from 18.0% (16.7%–19.4%) to 8.0% (7.0%–8.9%; paired reduction 10.0 pp, 8.7–11.4 pp) and markedly reduced horizontal error (*P* < 0.001; Fig. 2b,c), although its global composite ecological error norm (1.65) remained higher than that of locality Centre point (1.44; Fig. S2b) because initial text-geocoding errors limited search-window placement. These wild non-habitat reductions held consistently across all six continents and across both short and detailed locality labels (Supporting Information Fig. S2d and Table S4).

On the 100-specimen curator-timed subset, HabGeo (Gemini 4) matched expert human accuracy (3.4 versus 3.4 km, Wilcoxon *P* = 0.16) while cutting processing time nearly ninefold (from ∼3.5 min to 25 s per sheet) and reducing cost from US$160 to US$0.18 per 100 specimens; pairing HabGeo with open-weight Qwen3-VL ran even faster at US$0.07 per 100 specimens (Fig. 2d and Supporting Information Table S5). Relative to running the exact same base models on text alone, adding map rendering and visual verification introduced only US$0.06–0.14 of extra API cost per 100 specimens (Table S5). Across all 5,000 sheets, higher HabGeo confidence scores reliably tracked lower composite ecological error combining elevation, climate and land-cover mismatch (Spearman *ρ* = −0.29, *P* < 0.001; Supporting Information Table S6).

### Correcting elevation, thermal and habitat bias on vague locality labels

When historical specimen labels provided only a county or broad mountain name, HabGeo largely eliminated the non-habitat errors, downslope valley bias and the resulting warm climatic distortion seen across standard baselines (Fig. 3a,b; Supporting Information Fig. S3a,b and Supporting Information Tables S7–S8). Across 773 masked coarse-locality tasks spanning 13 specialist plants on six continents, gazetteer tools and bare text-only LLMs placed 23.0%–36.6% of records onto non-habitat land cover overall (up to 50.0% on county-only labels), with median elevation errors reaching ∼350–480 m on broad localities and ∼710–980 m on county-only labels (Table S7). On the exact same 773 tasks (scoring the ∼9% of visually rejected tasks at their unedited geocoded anchors so sample sizes remained identical across all methods), HabGeo kept pooled non-habitat placement at 1.8% (95% CI 0.9%–2.9%) with Gemini 4 and 1.7% (0.9%–2.6%) with open-weight Qwen3-VL (< 2% across both coarse tiers; Fig. 3a). These correspond to paired reductions of 34.8 pp (31.3–38.3 pp) relative to bare text-only Gemini 4 and 21.4 pp (18.2–24.6 pp) relative to bare text-only Qwen3-VL. Across all verified field occurrences, habitat-blind baselines systematically underestimated true collection elevation by 344–598 m, which produced a realized CHELSA warm bias of +1.7 to +2.9 °C in mean annual temperature (for example, dropping *Saussurea medusa* in Garzê County by 1,416 m from alpine scree down into a 3,378-m valley; Fig. 1b). HabGeo reduced signed elevation underestimation to 83–101 m (95% CI 63–127 m) and warm temperature bias to +0.2–0.3 °C (95% CI +0.1 to +0.4 °C; Fig. 3b; Table S8). Because local candidate search inside county limits reduced reliance on pretraining geographic memory (which had limited text-only Qwen3-VL on the global benchmark), HabGeo paired with open-weight Qwen3-VL also matched commercial Gemini 4 in horizontal accuracy on both broad and county-only labels (∼8 km and ∼21–22 km, respectively).

**Fig 3.**
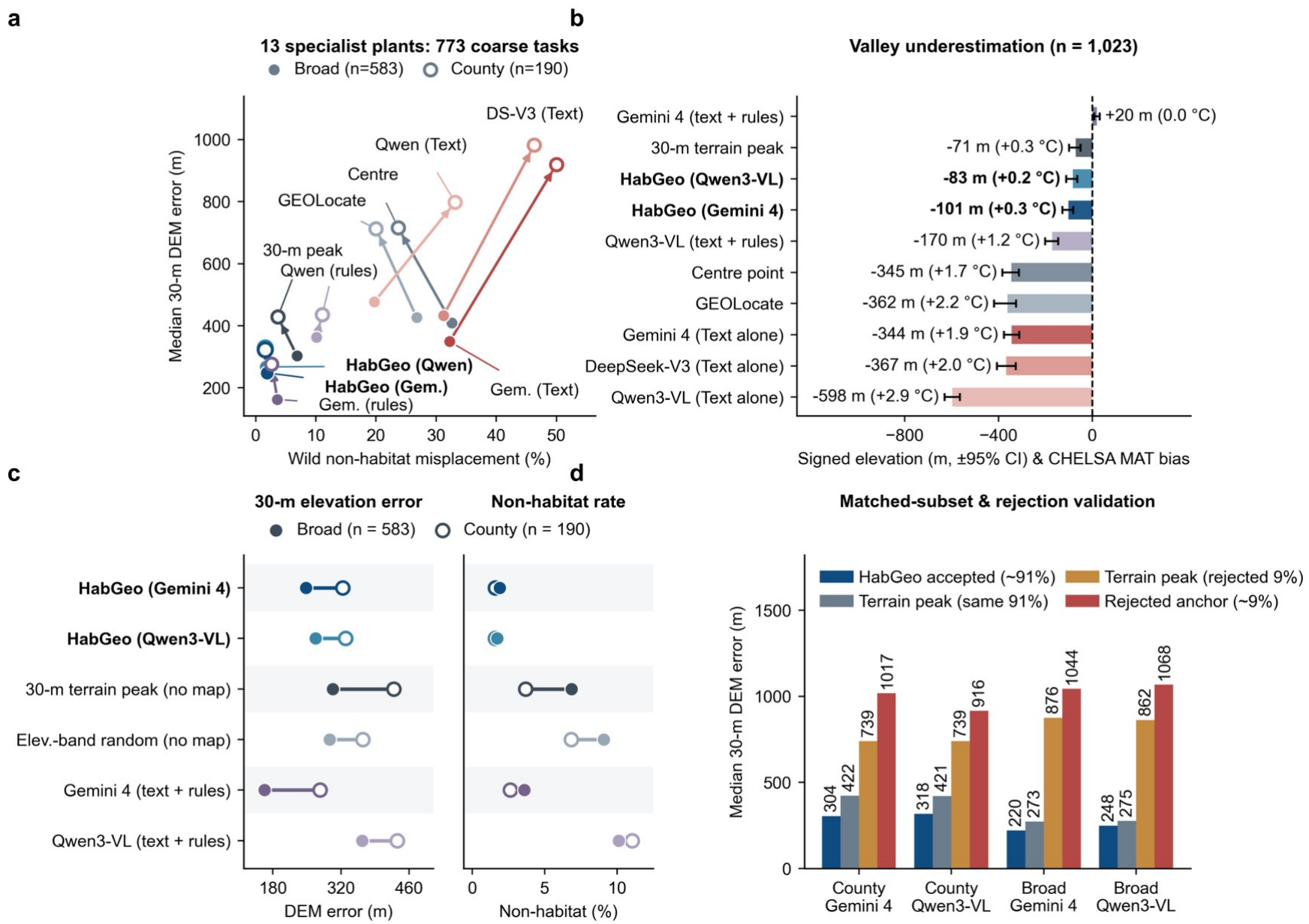
Correction of elevation and habitat bias across coarse county and mountain locality labels. **(a)** Straight-line trajectories from broad-locality labels (solid circles, *n* = 583) to county-only labels (open circles, *n* = 190) across 13 specialist plants in wild non-habitat misplacement (horizontal axis) versus median 30-m DEM elevation error (vertical axis), showing HabGeo alongside both bare text-only LLMs and text+rules / terrain-peak controls. **(b)** Signed median elevation offset with 95% bootstrap confidence intervals across all 1,023 field occurrences, together with directly measured median CHELSA v2.1 mean annual temperature (MAT) bias (°C) printed next to each bar. **(c)** Controlled ablations inside identical county boundaries and flora elevation bounds for elevation error (left) and wild non-habitat rate (right). **(d)** Matched-subset and rejection validation comparing HabGeo accepted tasks (∼91%, blue), 30-m terrain peak selection on that identical 91% subset (grey) and on the ∼9% rejected subset (amber), alongside rejected anchors (∼9%, red).

Controlled vision-free ablations inside the exact same county polygon and flora elevation band isolated the added value of visual map inspection beyond standard elevation and terrain filtering (Fig. 3c; Supporting Information Fig. S3c and Supporting Information Table S9). When provided identical flora elevation and habitat criteria as text without imagery, Gemini 4 (text + rules) achieved the lowest overall median elevation error on coarse labels (163 m broad, 277 m county; +20 m signed offset; Fig. 3a–c), but suffered elevated non-habitat failures on obligate microhabitat specialists without map inspection (such as 28.6% non-habitat placement for cliff-obligate *Clematis acerifolia* versus 0.0% under HabGeo, and 17.1% for *Espeletia grandiflora* versus 0.9%; substantial interspecific variation also persisted on broad-locality labels, with median DEM error reaching 1,037 m for *Araucaria araucana* under HabGeo; Fig. S3c), while Qwen3-VL (text + rules) remained at 10.1%–11.0% non-habitat misplacement (364–436 m elevation error). Similarly, vision-free 30-m terrain peak selection avoided gross elevation offsets (−71 m and +0.3 °C bias) yet left 6.1% (95% CI 4.4%–7.8%) non-habitat placement on highland terraced farms, quarries and mountain roads alongside 303–429 m median elevation error. Adding visual inspection of paired satellite and contour maps cut non-habitat misplacement to < 2% overall (paired reduction 4.3 pp, 95% CI 2.5–6.1 pp versus terrain peak selection across the 773 tasks) and significantly reduced horizontal distance (7.4–21.9 versus 11.6–27.7 km), absolute elevation error (248–330 versus 303–429 m) and temperature error (*P* < 0.05; Table S9).

HabGeo’s visual rejection mechanism (leaving labels unassigned when no suitable wild habitat is verified within three search rounds) further protected downstream analyses against unresolvable labels (Fig. 3d). HabGeo accepted ∼91% of tasks with zero urban placement and much lower elevation error than 30-m terrain peak selection evaluated on the exact same accepted subset (220–304 versus 273–422 m, Wilcoxon *P* < 0.005; Table S9). Conversely, on the ∼9% of vague labels rejected by visual inspection, even vision-free 30-m terrain peak selection suffered severe errors (739–876 m median elevation error versus 273–422 m on accepted labels) and forcing anchor placement surged errors to 916–1,068 m (Mann–Whitney *P* < 0.001; Fig. 3d). Across both the global 5,000-specimen benchmark and the 773-label coarse-locality benchmark, higher continuous HabGeo confidence scores consistently tracked lower composite ecological error (Spearman *ρ* = −0.29 and −0.37, respectively, both *P* < 0.001; Supporting Information Fig. S4a,b and Table S6).

### Improved ecological realism in fine-scale species distribution models

Although coordinate-level differences between HabGeo and strong baselines can appear modest in standard distance metrics alone (Table 1), propagating those points into fine-scale MaxEnt models revealed clear ecological differences (Fig. 4a–d; Supporting Information Fig. S5 and Supporting Information Tables S10–S11). Across 4,253 post-leakage GBIF records for five narrow-habitat plants, HabGeo retained visually verified wild field GPS coordinates unchanged for over 40% of accepted records within each study area, relocated unmapped or coarse entries onto verified landforms and excluded cultivated or unresolvable records (2,920 archive records evaluated within the fine-scale evaluation grid extents [2,524 accepted plus 396 visually rejected] and 147 accepted outside those grid boxes; 2,659 accepted regional records summarized in Table S2). Relative to models trained on raw GBIF, standard-cleaned GBIF (CoordinateCleaner) or text-only LLMs given the identical habitat rules, HabGeo substantially increased spatial niche overlap with independent field GPS models (mean Schoener’s *D* rising from 0.50–0.54 to 0.66 with Gemini 4 and 0.65 with Qwen3-VL; mean core-habitat intersection-over-union increasing from 0.27–0.31 to 0.37–0.38; Table S10). External hold-out discrimination remained near-saturated across all categorical treatments (mean AUC = 0.979 with Gemini 4 and 0.980 with Qwen3-VL across 211 independent field GPS sites, and 0.976–0.979 on spatially separated points ≥ 1 km from training cells; median continuous Boyce index = 0.94; Tables S10–S11). Consistently, projected suitable area spilling into flora-defined unreachable zones contracted by 97%, from 82,941–192,173 km^2^ under standard-cleaned and text + rules inputs across valleys, pastures and desert plains to 5,401 km^2^ with HabGeo (Gemini 4) and 10,789 km^2^ with open-weight Qwen3-VL, closely approaching the 2,103 km^2^ baseline from independent field GPS models (Fig. 4d; Table S10).

**Table 1.** Summary of georeferencing and ecological performance across the three empirical benchmarks.

| **Method** | **Global 5,000: Horiz. err. (km) / Elev. err. (m)** | **Global 5,000: Wild non-habitat (%) [95% CI]** | **Global 5,000: Forest woody hit (%) [95% CI]** | **13 specialists (773 tasks): Non-habitat (%) [95% CI]** | **13 specialists (1,023 pts): Signed elev. / MAT bias** | **5 endemics (MaxEnt): Schoener’s *D* / Disjoint AUC** | **5 endemics (MaxEnt): Unreachable area (km²)** |
|---|---|---|---|---|---|---|---|
| HabGeo (Gemini 4) | 3.3 / 51 | 2.3 [1.8–2.8] | 88.7 [85.7–91.5] | 1.8 [0.9–2.9] | −101 m / +0.3 °C | 0.66 / 0.976 | 5,401 |
| HabGeo (Qwen3-VL-235B) | 27.6 / 133 | 8.0 [7.0–8.9] | 76.3 [72.2–79.9] | 1.7 [0.9–2.6] | −83 m / +0.2 °C | 0.65 / 0.979 | 10,789 |
| Gemini 4 (Text alone) | 3.1 / 51 | 6.9 [6.0–7.8] | 79.5 [75.9–83.1] | 36.6 [33.1–40.0] | −344 m / +1.9 °C | - | - |
| Qwen3-VL-235B (Text alone) | 35.6 / 185 | 18.0 [16.7–19.4] | 64.7 [60.3–69.0] | 23.0 [20.1–26.1] | −598 m / +2.9 °C | - | - |
| Gemini 4 (text + rules) | - | - | - | 3.4 [2.2–4.7] | +20 m / 0.0 °C | 0.53 / 0.971 | 82,941 |
| Qwen3-VL-235B (text + rules) | - | - | - | 10.3 [8.3–12.5] | −170 m / +1.2 °C | 0.50 / 0.969 | 192,173 |
| GEOLocate | 23.4 / 138 | 18.8 [17.5–20.2] | 55.8 [51.1–60.3] | 25.1 [22.1–28.2] | −362 m / +2.2 °C | - | - |
| Locality centroid | 18.2 / 143 | 10.6 [9.6–11.7] | 69.7 [65.4–73.7] | 30.4 [27.2–33.8] | −345 m / +1.7 °C | - | - |
| Std-cleaned GBIF (CoordinateCleaner) | - | - | - | - | - | 0.54 / 0.971 | 180,869 |
| Cleaned GBIF + Flora elevation | - | - | - | - | - | 0.59 / 0.977 | 13,205 |
| Field GPS reference | - | - | - | - | 0 m / 0.0 °C | 1.00 / – | 2,103 |

Notes: Global 5,000 horizontal error is the 95% trimmed median distance; wild non-habitat (*n* = 3,180) and forest woody-cover hits (*n* = 468) report 10,000-resample bootstrap 95% CIs. GEOLocate metrics reflect its valid-coordinate subsets (*n* = 3,064 wild, *n* = 446 forest; Table S3). On 13 specialists, Text alone rows represent bare labels without habitat rules, whereas text + rules rows represent vision-free LLMs supplied with the identical flora elevation and habitat rules used by HabGeo (vision-free 30-m terrain peak selection yielded 6.1% [4.4–7.8] non-habitat and −71 m / +0.3 °C bias; Table S9). For 5 endemics, Schoener’s *D* is evaluated against independent field GPS MaxEnt models and Disjoint AUC uses hold-out field points ≥ 1 km from training cells; complete treatments and exact *P* values appear in Tables S3–S12.

**Fig 4.**
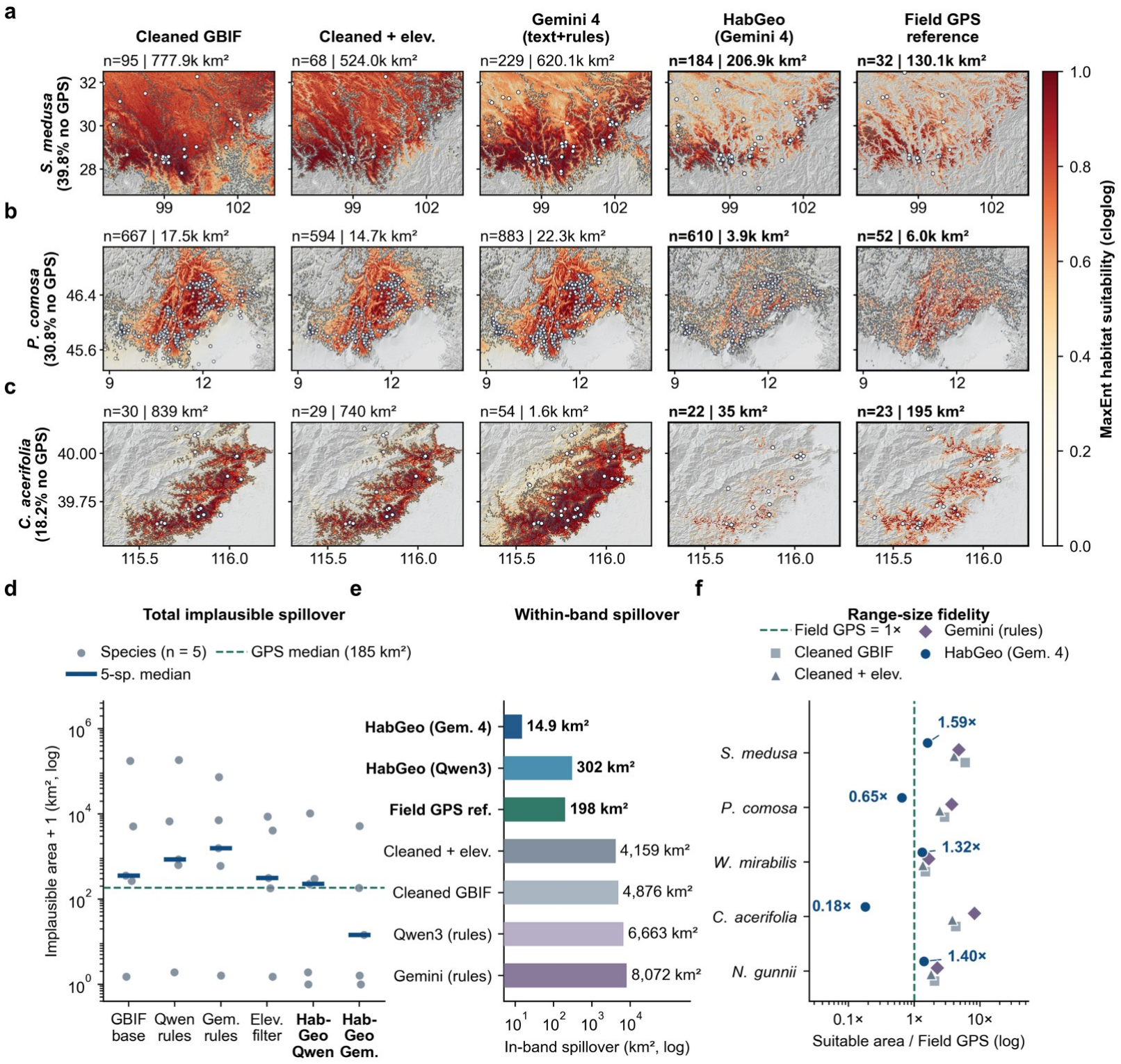
Impact of visual georeferencing on fine-scale species distribution models. **(a–c)** MaxEnt habitat suitability maps (cloglog scale) for *Saussurea medusa* **(a)**, *Physoplexis comosa* **(b)** and *Clematis acerifolia* **(c)** across five treatments (left to right: cleaned GBIF, cleaned plus flora elevation bounds, Gemini 4 (text+rules), HabGeo (Gemini 4) and independent field GPS reference; white circles mark training points and soft grey dotted contours enclose unsuitable-zone predictions ≥ 0.5). **(d)** Implausible suitable area across all five species (grey dots) with five-species medians (blue bars) and the field GPS reference median (185 km^2^, dashed green line). **(e)** Within-band false suitability (km^2^, logarithmic scale) on valley floors and dry plains across the three terrain- or moisture-limited endemics, including the field GPS reference (198 km^2^). **(f)** Ratio of predicted high-suitability area to independent field GPS reference area across all five specialists, illustrating closer agreement toward 1.0× for *S. medusa, W. mirabilis* and *N. gunnii* (1.32×–1.59×), moderate contraction on *P. comosa* (0.65×), and conservative over-contraction below the reference on *C. acerifolia* (0.18×).

Side-by-side controls confirmed that neither record screening alone nor post-hoc flora elevation filtering nor text + rules LLMs removed false suitability inside the permitted elevation band without visual relocation (Fig. 4e; Supporting Information Fig. S6 and Supporting Information Table S12). Screening out contaminated points without relocating coarse records still left large expanses of implausible suitability (30,845 km^2^ with Qwen3-VL and 108,966 km^2^ with Gemini 4 summed across the five species; Table S10). Adding published flora elevation bounds to standard-cleaned GBIF curbed out-of-elevation spillover on alpine peaks, yet across the three endemics limited by microtopography or moisture (*Clematis acerifolia, Physoplexis comosa* and *Welwitschia mirabilis*) it yielded lower niche overlap (mean *D* = 0.59) and still left 4,159 km^2^ (21× the 198 km^2^ field GPS reference) of false suitability on flat valleys and dry plains strictly inside the permitted elevation band—even worse under Gemini 4 (text + rules) (8,072 km^2^) and Qwen3-VL (text + rules) (6,663 km^2^). By contrast, HabGeo (Gemini 4) removed 99.6% of in-band false area relative to elevation-filtered GBIF (99.8% relative to Gemini 4 (text + rules)), leaving just 14.9 km^2^ (0.08× the field GPS reference; Qwen3-VL: 302 km^2^; Field GPS reference: 198 km^2^), a contraction confirmed across all 150 equal-sample-size rarefied models (99% in-band reduction; Fig. S6b and Table S12).

Species-level suitability maps and range-size ratios illustrated both the value of source-level visual curation and the trade-off against overly tight corridor contraction (Fig. 4a–c,f; Fig. S5 and Tables S6, S11). For China’s Class II protected cliff shrub *C. acerifolia*, valley-floor roadside photographs caused standard-cleaned GBIF, elevation-filtered GBIF and Gemini 4 (text + rules) to predict broad valley suitability (740–1,610 km^2^); relocating valley points onto limestone cliffs with HabGeo eliminated gentle-slope spillover but overshot below the 195 km^2^ independent field GPS benchmark (contracting to 35 km^2^, 0.18× ratio; Fig. 4c,f), reflecting conservative corridor under-prediction relative to the reference (core IoU 10.9% versus 12.8% under elevation filtering). *Physoplexis comosa* contracted toward the 6,014 km^2^ field reference at 3,890 km^2^ (0.65×) with substantially improved core IoU (46.7% versus 26.7%), whereas *S. medusa, W. mirabilis* and *N. gunnii* converged closer to the 1.0× reference at 1.32×–1.59× (Fig. 4a,b,f, Fig. S5 and Tables S10–S11). Across the 2,524 in-domain accepted archive records evaluated in field GPS models, higher HabGeo confidence scores showed a weak positive trend in reference suitability (47.6% → 84.2% → 76.7% → 84.4%; Spearman *ρ* = +0.11, *P* < 0.001; Qwen3-VL *ρ* = +0.32), whereas over half (56.3%) of the 396 visually rejected in-domain records had original coordinates falling inside unreachable zones (Fig. S4c and Table S6).

Comparing the two visual backbones directly across benchmarks showed a clear context-dependent pattern (Table 1). On unconstrained global specimens, commercial Gemini 4 outperformed open-weight Qwen3-VL in both horizontal distance (3.3 versus 27.6 km) and wild non-habitat exclusion (2.3% versus 8.0%, McNemar *P* < 0.001), whereas across the 773 county- and terrain-constrained specialist tasks both models achieved virtually identical non-habitat exclusion (1.8% versus 1.7%, McNemar *P* = 1.00) and statistically indistinguishable elevation error (Wilcoxon *P* = 0.057), as well as closely matched downstream niche overlap (*D* = 0.66 versus 0.65), with Gemini 4 removing slightly more residual edge suitability (5,401 versus 10,789 km^2^). Overall performance across all three empirical benchmarks is summarized in Table 1.

## Discussion

### From horizontal proximity to visual microhabitat verification

Automated georeferencing has long been treated as a geometric problem: minimizing two-dimensional horizontal distance between an estimated coordinate and a named locality. Our results show that horizontal proximity alone is ecologically insufficient (Figs 1b, 2a, 3b). Wild plant distributions depend on local slope, substrate, hydrology and topographically buffered microclimates (Lembrechts *et al*., 2019). Even if an estimated coordinate lies within a few kilometres of a place name, landing on a valley road, rooftop or farm field rather than an adjacent cliff, scree slope or forest interior distorts its ecological signal. Previous automated methods could not reliably avoid such errors because gazetteers, road rules, text-only LLMs and cartographic map parsers do not observe real vegetation cover or fine-scale terrain.

HabGeo automates the central visual check of manual georeferencing (Fig. 1a,c). Within the pipeline, administrative polygons and terrain calculations only narrow the search to a few plausible local candidate windows; the decisive step is joint inspection of paired optical satellite imagery and contour maps by a VLM. Our ablations highlight why supplying ecological rules as text without map vision is insufficient: even though Gemini 4 (text + rules) achieved strong median elevation accuracy on coarse labels (163–277 m), lack of surface sight caused 28.6% non-habitat placement on cliff-obligate *Clematis acerifolia* and propagated into 8,072 km^2^ of within-band MaxEnt valley spillover versus 14.9 km^2^ under HabGeo (Fig. 4e). When locality text is too vague to verify a matching wild site, leaving the record unassigned prevents guesswork from entering downstream analyses (Fig. 3c,d).

### Impacts of upstream coordinate quality on downstream ecological inference

Consistent with earlier studies of positional uncertainty in species distribution modelling (Marcer *et al*., 2022; Moudrý *et al*., 2024), our benchmarks show that upstream georeferencing errors are not random noise that averages out across large datasets, but systematic directional biases. Because settlements, roads and convenient sampling viewpoints cluster on valley floors, centroid placement and roadside records pull mountain and specialist collections toward lower, warmer valley environments (Park & Davis, 2017). Across the six-continent specialist benchmark, this downslope shift led standard baselines to underestimate collection elevation by 344–598 m and introduce a +1.7 to +2.9 °C warm bias in mean annual temperature, whereas HabGeo narrowed that warm bias to +0.2–0.3 °C (Figs 1b, 3b).

These biases are amplified once coordinates enter fine-scale downstream analyses. Even when HabGeo and strong baselines look similar in conventional horizontal-distance metrics (for example, text-only Gemini 4 achieved a 3.1-km median error, and roadside photographs taken below cliffs are often offset by only tens to hundreds of metres) or show near-saturated hold-out AUC (∼0.97–0.98; Fig. S6c,d), MaxEnt algorithms misassign valley climates and gentle slopes to the species’ realized niche, creating broad range overpredictions invisible in point-distance summaries alone. Source-level visual curation with HabGeo removed 97% of unreachable predicted suitability across five narrow-habitat species (and 99.6% of false valley suitability inside published elevation bands), bringing predictions closer to independent field GPS models in spatial overlap and spillover control across all 150 equal-sample-size rarefied runs (Fig. 4a–e; Table 1). Because even a handful of misplaced valley records can likewise distort IUCN Red List conservation assessments and reserve plans (Nic Lughadha *et al*., 2019), restoring coordinates to realistic wild habitats before analysis is more direct than post-hoc adjustment—while remembering to monitor conservative over-contraction when strict slope and visual filters omit peripheral occurrences (as in *C. acerifolia* contracting to 35 km^2^ versus the 195 km^2^ field GPS model; Fig. 4c,f).

### Practical deployment and model selection

Researchers and curators can match HabGeo’s modes and VLM backbones to their specific tasks (Table 1; Tables S3, S5). For routine institutional digitization backlogs, running the general mode (excluding towns, roads and cropland) together with visual rejection of vague labels and calibrated 0–1 confidence scores provides a low-cost way to audit and rescue unmapped records before GBIF publication. For conservation assessments and targeted surveys of threatened specialists, pairing published flora elevation limits with microtopographic presets recovers narrow cliff, scree or ravine corridors. Distributed under the MIT License as both a Python package and an interactive AI assistant skill that runs without a separate API key (https://github.com/Jhe1004/HabGeo), HabGeo supports both institutional API batches at US$0.07–0.18 per 100 sheets and zero-setup interactive verification of smaller datasets.

Comparing the two visual models offers clear guidance for model choice. On unconstrained global collections with varied locality styles, commercial Gemini 4 is stronger at initial free-text geocoding (3.1 versus 35.6 km before visual map inspection; Table S3) and fine land-cover discrimination, making it well suited for heterogeneous global backlogs. Once county polygons and microtopographic windows constrain the search, however, open-weight Qwen3-VL matches Gemini 4 in habitat fidelity while running faster (∼17 versus 25 s per specimen) at less than half the API cost (US$0.07 versus US$0.18 per 100 specimens; Table S5). Open-weight models are therefore a practical, low-cost and locally controllable choice for regional curation, specialist studies, privacy-sensitive threatened taxa and workflows requiring fixed local weights.

### Limitations and practical scope

Three practical boundaries should be kept in mind when applying HabGeo. First, historical land-use change and specialized habitat preferences require attention. Many historical sheets were collected decades ago, whereas HabGeo inspects contemporary satellite imagery by default; where former natural vegetation has since become farmland or towns, contemporary visual checks may relocate or reject the site, so older records from rapidly developing regions should be checked against collection dates or paired with archival aerial imagery where available. Likewise, default exclusions of buildings, roads, cropland and open water target wild terrestrial plants; studies on roadside weeds, synanthropic taxa or aquatic and riparian plants should relax those exclusions in the custom rules.

Second, prior habitat rules should fit the research question. Specialist mode uses published flora elevation limits and landform presets to refine coarse localities, which works well for taxa with stable, well-documented habitats. However, when historical specimens are used to track climate-driven phenological shifts or elevational range migrations (Bloom *et al*., 2018; Lang *et al*., 2019), or to study biological invasions and range-margin expansion, fixed historical elevation bounds could pull genuine edge shifts back into old ranges. Such studies should disable flora elevation bounds and use only the general artificial-surface exclusion mode.

Third, long-term reproducibility and basemap licensing require practical care. Commercial online VLMs change across provider updates; setting temperature = 0 reduces run-to-run variation within a single period but cannot guarantee identical outputs across future updates, so strict long-term reproducibility calls for recording model versions and query dates, archiving prompts and raw outputs, or running open-weight models locally. Bulk automated retrieval of commercial basemaps such as Esri World Imagery must also follow provider terms, and institutional pipelines can substitute locally licensed aerial imagery or open Sentinel-2 composites directly within the same workflow. Overall, bringing paired satellite and contour map inspection into automated georeferencing closes the habitat-verification gap at nearly the same low cost as text-only processing, making tens of millions of historical plant collections more reliable for ecological modelling, biogeography and conservation.

## Acknowledgements

We thank Y. Xie and colleagues for sharing their global 5,000-specimen benchmark dataset, the Harvard University Herbaria for open specimen imagery (A 00429748, Fig. 1a), and the herbaria, curators and field botanists who contribute digitized specimen records through GBIF. This work was supported by the National Natural Science Foundation of China (grant no. 32270223 to L.X.). During the preparation of this work, the authors used Gemini Carbon (Google) to assist with software programming and English editing; all code, analyses and text were verified by the authors, who take full responsibility for the publication.

## Author contributions

J.H. conceived the study, designed the methodology, wrote the software, curated the data, performed the formal analysis and visualization, and drafted the manuscript. J.H., J.C. and J.X. carried out the validation. J.H., J.C., J.X. and L.X. reviewed and edited the manuscript. J.H. and L.X. supervised and administered the project. L.X. acquired the funding.

## Data availability

All benchmark metrics, statistical tests, species breakdowns and MaxEnt outputs are provided in Supporting Information Tables S1–S12, and complete prompt templates are given in Supporting Information Notes S1. The 5,000-specimen benchmark of Xie *et al*. (2025) is available on Zenodo (https://doi.org/10.5281/zenodo.17121699). Public occurrences were retrieved from GBIF (https://www.gbif.org; identifiers in Table S2), alongside Copernicus GLO-30 DEM (https://registry.opendata.aws/copernicus-dem/), ESA WorldCover 10-m v200 (https://doi.org/10.5281/zenodo.7254221) and CHELSA v2.1 (https://chelsa-climate.org). Exact GPS coordinates for poaching-sensitive taxa are rounded to 0.1 degrees publicly and are available from the corresponding authors upon reasonable non-commercial request. The HabGeo Python package, curation interface, AI agent skill, landform presets, raw model outputs and reproduction scripts are openly available for peer review and reuse on GitHub (https://github.com/Jhe1004/HabGeo) under the MIT License and are archived on Zenodo (https://doi.org/10.5281/zenodo.24717299).

## Supporting Information

Additional Supporting Information may be found online in the Supporting Information section at the end of the article.

**Notes S1** Terrain-scoring equations, adaptive map specifications, VLM prompt templates and benchmark evaluation protocols.

**Fig. S1** Slope-priority component curves, adaptive contour and topographic position index (TPI) rules, and four independent Stage 1 verification examples.

**Fig. S2** Global 5,000-specimen wild-habitat rescue map, composite ecological error, horizontal distance ECDF and six-continent wild non-habitat placement.

**Fig. S3** Temperature error, within-benchmark composite error and species-level performance across 13 habitat-specialist plants on 773 deduplicated coarse labels.

**Fig. S4** Unified continuous-formula confidence calibration across all three benchmarks (n = 5,000, n = 773 and n = 2,920 in-domain archive sites).

**Fig. S5** Downstream MaxEnt habitat suitability predictions for *Welwitschia mirabilis* and *Nothofagus gunnii*.

**Fig. S6** Downstream screening-only controls, 150-model equal-sample-size rarefaction and external / spatially disjoint hold-out AUC.

**Table S1** Species-level localization performance across 13 habitat-specialist vascular plants on six continents.

**Table S2** Record screening counts and strict spatial hold-out audit for public GBIF archives of five specialist species.

**Table S3** Localization accuracy and land-cover placement on the global 5,000-specimen benchmark.

**Table S4** Continental and locality-length breakdown of horizontal error on the global 5,000-specimen benchmark.

**Table S5** Georeferencing accuracy, wall-clock runtime and API cost on the 100-specimen manual timing subset.

**Table S6** Calibration of HabGeo confidence scores across all three empirical benchmarks.

**Table S7** Localization performance across 773 deduplicated coarse-locality tasks (190 county-only and 583 broad-locality labels).

**Table S8** Localization summary across all 1,023 un-deduplicated field-measured GPS occurrences.

**Table S9** Paired statistical comparisons between HabGeo and baseline or control methods across 773 coarse-locality tasks.

**Table S10** Summary of downstream MaxEnt species distribution models across five specialist plants on four continents.

**Table S11** Complete evaluation metrics for all 50 primary MaxEnt models across five specialist species and 10 input treatments.

**Table S12** Equal-sample-size random rarefaction sensitivity analysis across 150 MaxEnt models.

