## Supporting Information Notes S1 and Figs S1-S6 for "Visual microhabitat verification resolves ecological bias in automated plant georeferencing"

[1]School of Ecology and Nature Conservation, Beijing Forestry University, Beijing 100083, China.
[2]Ecological Conservation, Restoration and Resource Utilization in Forest and Wetland Key Laboratory of Sichuan Province, Sichuan Academy of Forestry, Chengdu 610081, China.
[*]Authors for correspondence: Jian He (hejian@bjfu.edu.cn); Lei Xie (xielei@bjfu.edu.cn)


#### Contents


- **Notes S1**: Terrain-scoring equations, adaptive map specifications, VLM prompt templates and benchmark evaluation protocols
- **Figs S1–S6**: Supplementary figures and legends (ordered strictly by first citation in the manuscript)
- **Tables S1–S12**: Titles and descriptions for the accompanying Excel workbook (Supporting_Information_Tables_S1_to_S12.xlsx)


#### Notes S1 | Terrain-scoring equations, adaptive map specifications, VLM prompt templates and benchmark evaluation protocols

##### 1. Independence from climatic rasters and initial record screening

HabGeo operates exclusively on place-name boundaries (OpenStreetMap Nominatim and ArcGIS World Geocoder), global 30-m digital elevation data (Copernicus GLO-30 DEM) and optical satellite photography (Esri World Imagery). No temperature, precipitation or bioclimatic grids enter any step of georeferencing, ensuring that coordinate placement remains independent of climatic predictors when the resulting coordinates are used in niche or species distribution models.

Before geographic lookup, HabGeo removes records that do not represent wild populations or carry deliberately obscured coordinates. Cultivated records are identified when collection metadata indicate living specimens, cultivated or introduced status, or collection within botanical gardens, arboreta, greenhouses, nurseries or university campuses. Records carrying conservation geoprivacy generalizations are identified when data-generalization or information-withheld notes state that coordinates were rounded or coarsened. Remaining records sharing identical locality strings and raw coordinates are evaluated once. When a specimen already carries field-recorded coordinates inside the native range with stated uncertainty $\leq 250$ m (or at least four non-zero decimal places where uncertainty was unrecorded), HabGeo inspects its immediate neighbourhood in round 1. If the point satisfies the species’ elevation and minimum-slope bounds ($\geq 20°$ on 30-m DEM for vertical cliff specialists such as *Clematis acerifolia* and *Physoplexis comosa*) and passes visual verification on satellite and contour maps, the original field coordinates are retained at zero displacement. Across the five specialist archives in the distribution-modelling benchmark, 2,920 in-domain records fell within the fine-scale evaluation grid extents (2,524 accepted plus 396 visually rejected), while 147 accepted records lay outside those evaluation grid bounding boxes (yielding 2,659–2,671 accepted records across broader regional summaries); 41.3% (1,099 of 2,659) and 44.2% (994 of 2,251) of accepted records were retained in place at zero displacement under Gemini 4 and Qwen3-VL, respectively.

#### 2. Geodesic offset projection and county-boundary constraint

For detailed labels containing directional bearings and distances from a named place (distance $d$ and azimuth $\theta$ from anchor $(\phi_0, \lambda_0)$), the target centre $(\phi_1, \lambda_1)$ is projected on a sphere of mean Earth radius $R = 6,371.0\,\text{km}$:

$$\phi_1 = \arcsin\left(\sin\phi_0 \cos\frac{d}{R} + \cos\phi_0 \sin\frac{d}{R} \cos\theta\right) (1)$$

$$\lambda_1 = \lambda_0 + \text{atan2}\left(\sin\theta \sin\frac{d}{R} \cos\phi_0, \cos\frac{d}{R} - \sin\phi_0 \sin\phi_1\right) (2)$$

If a resolved sub-locality lies more than 130 km from its stated parent administrative unit, or when a parent county boundary $B_{\text{parent}}$ is available alongside a sub-locality box $B_{\text{sub}}$, the search region $B_{\text{AOI}}$ is constrained to $B_{\text{sub}} \cap B_{\text{parent}}$ whenever their intersection is non-empty (and falls back to $B_{\text{parent}}$ otherwise), preventing same-name villages or mountains in distant regions from misdirecting the search.

#### 3. Terrain derivatives, landform scoring equations and paired map specifications

Within $B_{\text{AOI}}$, Copernicus GLO-30 elevation tiles are resampled by bilinear interpolation to compute local slope $S(x, y)$ (in degrees) and local topographic position index $\text{TPI}(x, y) = E(x, y) - \overline{E}_{N_r(x, y)}$, where $\overline{E}_{N_r(x, y)}$ is the mean elevation of the surrounding neighbourhood. Within the target elevation band $E_{\min} \le E(x, y) \le E_{\max}$, candidate priority scores $F(x, y)$ for the five landform presets (slope components illustrated in Fig. S1a) are defined as follows. For steep cliffs and gorges:

$$F_{\text{cliff}} = 2.0\,S + 0.25\,|\text{TPI}| (3)$$

For alpine scree slopes and ridges:

$$F_{\text{scree}} = \begin{cases} 40 - |S - 33|, & 18^\circ \le S \le 52^\circ \\ 5.0, & \text{otherwise} \end{cases} + 0.35 \max(\text{TPI}, 0) + 0.01 \max(E - 3800, 0) (4)$$

For incised stream ravines:

$$F_{\text{ravine}} = \begin{cases} 35 - |S - 24|, & 10^\circ \le S \le 45^\circ \\ 8.0, & \text{otherwise} \end{cases} + 0.60 \max(-\text{TPI}, 0) (5)$$

For arid ephemeral washes:

$$F_{\text{wash}} = \begin{cases} 40 - 4.0\,|S - 1.5|, & S \le 6.0^\circ \\ \max(0, 20 - 2.0\,S), & S > 6.0^\circ \end{cases} + 1.50 \max(-\text{TPI}, 0) (6)$$

For subalpine cirques and montane slopes:

$$F_{\text{cirque}} = \begin{cases} 32 - |S - 20|, & 8^\circ \le S \le 38^\circ \\ 8.0, & \text{otherwise} \end{cases} + 0.25\,|\text{TPI}| (7)$$

Researchers using custom habitat criteria can adjust the preferred slope interval, ridge-or-valley TPI weight and elevation range directly. Up to four candidate sites (A–D) separated by at least 120 m are selected by non-maximum suppression within each 800 m × 800 m focus window. Each focus window is rendered as two pixel-aligned 1,024 × 1,024 images: optical satellite imagery and a monochrome hillshade overlaid with minor/major contour lines adapted to window relief (> 600 m relief: 20 m / 100 m; 60–600 m relief: 10 m / 50 m; 22–60 m relief: 2 m / 10 m; ≤ 22 m relief: 1 m / 5 m; Fig. S1b). When remote Copernicus GLO-30 DEM tile requests encountered transient online rate limits during batch rendering, affected windows rendered blank contours (4.5% [130 / 2,912] of cached Stage 1 dual-view plates and 13.6% [574 / 4,209] of cached Stage 3 plates); in those cases, the VLM inspected the paired 1,024 × 1,024 optical satellite imagery together with candidate terrain metrics, and the distributed open-source package supports local DEM tile caching to avoid online throttling.

#### 4. Composite ecological error, confidence calibration and benchmark evaluation metrics

To summarize multi-variable environmental accuracy without arbitrary weights on the global 5,000-specimen benchmark and the 773-label coarse-locality benchmark, we computed a standardized four-variable Euclidean ecological error norm $\lVert e_{\mathrm{eco},i} \rVert_2 = \sqrt{\sum_{k=1}^{4} \left( e_{i,k} / \sigma_k \right)^2}$ across elevation error, mean annual temperature error, annual precipitation error and binary non-habitat misplacement, where $\sigma_k$ is the within-benchmark pooled standard deviation of variable $k$ across methods.

For cross-benchmark confidence calibration (Fig. S4 and Table S6), each accepted record is scored via the continuous formula $\mathrm{Conf} = \sqrt{S_{\mathrm{loc}} \cdot S_{\mathrm{vis}}}$, with spatial locality precision $S_{\mathrm{loc}} = (1 + L / 10)^{-1}$ (where $L$ is the search-window span or geographic radius in km) and search directness $S_{\mathrm{vis}} = 1 - (r - 1) / 3$ across visual verification rounds $r \in \{1, 2, 3\}$ (set to 0.67 for Qwen3-VL fallback anchors and 0 for visually rejected tasks). In the distributed Python package exporter, $S_{\mathrm{loc}}$ (0.56–1.00) and $S_{\mathrm{vis}}$ (0.62–1.00) can alternatively be assigned via discrete locality-specificity tiers.

In the downstream MaxEnt v3.4.4 modelling benchmark across five specialist plants, environmental grids combined CHELSA v2.1 bioclimatic layers with native 30-m DEM elevation, slope and TPI at habitat-appropriate grid resolutions (60 m for *Clematis acerifolia* and *Nothofagus gunnii*, 90 m for *Physoplexis comosa*, 180 m for *Welwitschia mirabilis* and 270 m for wide-ranging *Saussurea medusa*). MaxEnt models were fitted with removeduplicates=true, default regularization and complementary log-log (cloglog) suitability output. Ecologically implausible area was measured where predicted suitability ≥ 0.5 overlapped physiologically or topographically unreachable masks defined from published floras (outside flora elevation bounds or violating hard slope/aridity limits: slope < 20° on cliffs for *C. acerifolia* and *P. comosa*, and annual precipitation > 200 mm or steep rocky slopes > 12° for *W. mirabilis*). To verify that range improvements were not driven by differences in sample size, we also conducted an equal-sample-size subsampling analysis across six core input treatments, drawing the common minimum number of occupied grid cells per species (*C. acerifolia*: 19; *S. medusa*: 68; *N. gunnii*: 291; *W. mirabilis*: 431; *P. comosa*: 487) without replacement across random replicates (150 models in total; Fig. S6b and Table S12).

#### 5. Complete VLM prompt templates and API execution metadata

All visual georeferencing benchmark queries were executed between 22 and 27 November 2026 using identical prompts across commercial Gemini 4 (gemini-4-neon-low) and open-weight Qwen3-VL (qwen/qwen3-vl-235b-a22b-instruct, denoted Qwen3-VL-235B). Inference was run at temperature = 0 to reduce output stochasticity. Below are the exact prompt templates passed alongside the co-registered $1,024 \times 1,024$-pixel optical satellite and contour image pairs.

##### Template A: General-tier microhabitat selection (Global 5,000-specimen benchmark; run_stage2_5000_dual1024.py)

```
You are an expert field botanist selecting the SINGLE best candidate location ('A',
'B', 'C', or 'D') for plant specimen `{species}`.
Verbatim locality: {verbatim_locality}
Expected microhabitat: {expected_microhabitat}
{exclusion_note}
Image 1 (`{sat_filename}`): Full-size 1024x1024 High-Res Optical Satellite with thin
hollow cyan circles marking Candidates A, B, C, D ({cand_elevations}).
Image 2 (`{cnt_filename}`): Vector-Rendered 1024x1024 Contour Map of the exact same
footprint (NO artificial slope coloring).

Choose the single best letter ('A', 'B', 'C', or 'D'). Reply strictly as ONE-LINE JSON:
{"best": "A"}
```

Where {exclusion_note} defaults to "Avoid urban buildings, paved roads, cropland, and open water unless the locality explicitly states so." (or "Note: label explicitly allows {exempt}." when a collector note explicitly specifies roadside, cultivated or riparian context).

##### Template B: Specialist-tier macro sub-box selection (run_stage1_1055_dual1024.py, dual_model_macro_select)

```
You are an expert field botanist visually inspecting {region_label} (span ~{span_km}
km) for {species}.
Image 1 (`{sat_filename}`): Full-size 1024x1024 Optical Satellite image.
Image 2 (`{topo_filename}`): Full-size 1024x1024 OpenTopoMap (place names, rivers,
contour lines, elevations) of the EXACT same region.
Sub-boxes `1`, `2`, `3`, `4` ({box_km}x{box_km} km each) are marked identically on both
images.
Authoritative Flora habitat & elevation: {flora_verbatim}

Select the SINGLE best sub-box (`1`, `2`, `3`, or `4`) whose satellite surface and
OpenTopoMap contours/elevation best match the Flora habitat, plus a `backup_box`
(`1`..`4`).
Reply strictly as ONE-LINE JSON: {"best_box": 1, "backup_box": 2}
```

##### Template C: Specialist-tier 800-m microhabitat verification and visual rejection (run_stage1_1055_dual1024.py, build_micro_prompt)

```
You are an experienced field botanist inspecting an 800x800 m close-up to select the
best wild microhabitat for {species}, or reject if the area is clearly non-habitat.
Image 1 (`{sat_filename}`): Ultra-High-Res 1024x1024 Optical Satellite image with thin
hollow cyan circles marking Candidates A, B, C, D ({cand_elevations}) -- circle
interiors are 100% unobstructed.
Image 2 (`{cnt_filename}`): Vector-Rendered 1024x1024 Contour Map of the EXACT same
800x800 m area (thin lines = minor interval, bold labeled lines = major interval; NO
artificial slope color-coding!).

Authoritative Flora habitat & elevation: {flora_verbatim}

BALANCED FIELD EVALUATION RULES:
1. SELECT the single best candidate ('A', 'B', 'C', or 'D') whenever at least one
circle sits in a genuine natural wild setting matching the Flora elevation and
landform/surface (real wild habitats naturally contain mixed textures; do NOT over-
reject genuine wild mountain/desert/forest habitats!).
2. Output `"NONE"` ONLY IF ALL FOUR candidates (A, B, C, D) clearly fail (e.g., all
fall on urban buildings, botanical gardens, cropland/pasture, paved roads, open water,
or completely wrong landform/elevation).

Reply strictly as ONE-LINE JSON (replace BEST_CHOICE with A, B, C, D, or NONE):
{"best": "BEST_CHOICE", "observed": "short factual description"}
```

### Supporting Information Figures (Figs S1–S6)

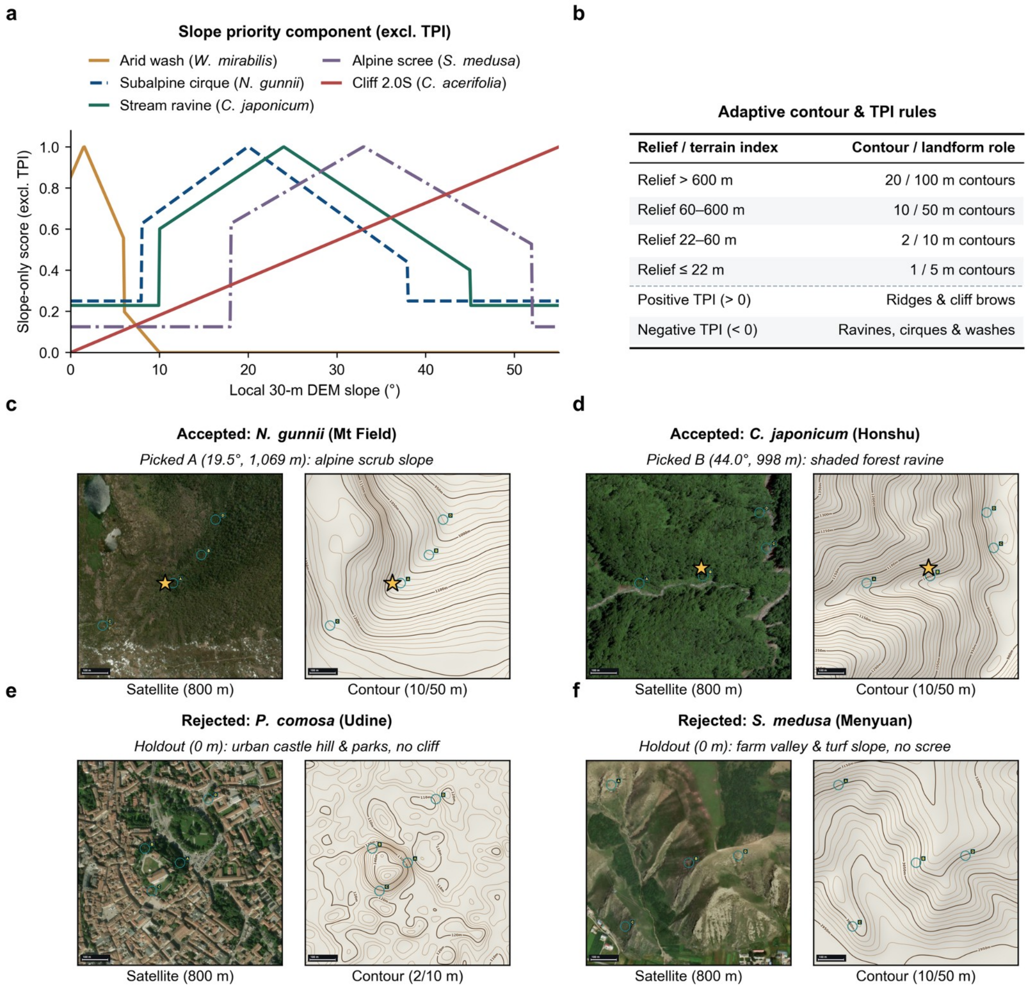



**b**

**Adaptive contour & TPI rules**

| Relief / terrain index | Contour / landform role |
| --- | --- |
| Relief > 600 m | 20 / 100 m contours |
| Relief 60–600 m | 10 / 50 m contours |
| Relief 22–60 m | 2 / 10 m contours |
| Relief ≤ 22 m | 1 / 5 m contours |
| Positive TPI (> 0) | Ridges & cliff brows |
| Negative TPI (< 0) | Ravines, cirques & washes |

**Fig. S1 | Slope priority component, adaptive contour rules and independent visual verification plates. a**, Normalized slope-only priority curves ($F_{\text{slope}}$, excluding the additive TPI term in equations (3)–(7)) across five microtopographic presets; the cliff curve illustrates the linear slope component $2.0\,S$ prior to adding $|\text{TPI}|$. **b**, Adaptive minor/major contour intervals scaled to local window relief (> 600 m: 20/100 m; 60–600 m: 10/50 m; 22–60 m: 2/10 m; ≤ 22 m: 1/5 m) and the topographic interpretation of positive versus negative TPI values. **c–f**, Four independent Stage 1 paired verification examples (1,024 × 1,024 pixels, zero overlap with Fig. 1c; yellow stars offset adjacent to selected circles so centres remain clear): **c**, accepted subalpine cirque slope for *Nothofagus gunnii* (Mount Field; picked A at 19.5°, 1,069 m, avoiding alpine tarns); **d**, accepted shaded forest ravine for *Cercidiphyllum japonicum* (Honshu, Japan; picked B at 44.0°, 998 m, avoiding built-up areas and roads); **e**, visually rejected record for *Physoplexis comosa* (Udine, Italy; retained as 0 m holdout because all candidates lie on an urban castle hill and parks with no exposed dolomite cliff); and **f**, visually rejected record for *Saussurea medusa* (Menyuan; retained as 0 m holdout because candidates lie above valley farmland without alpine scree).

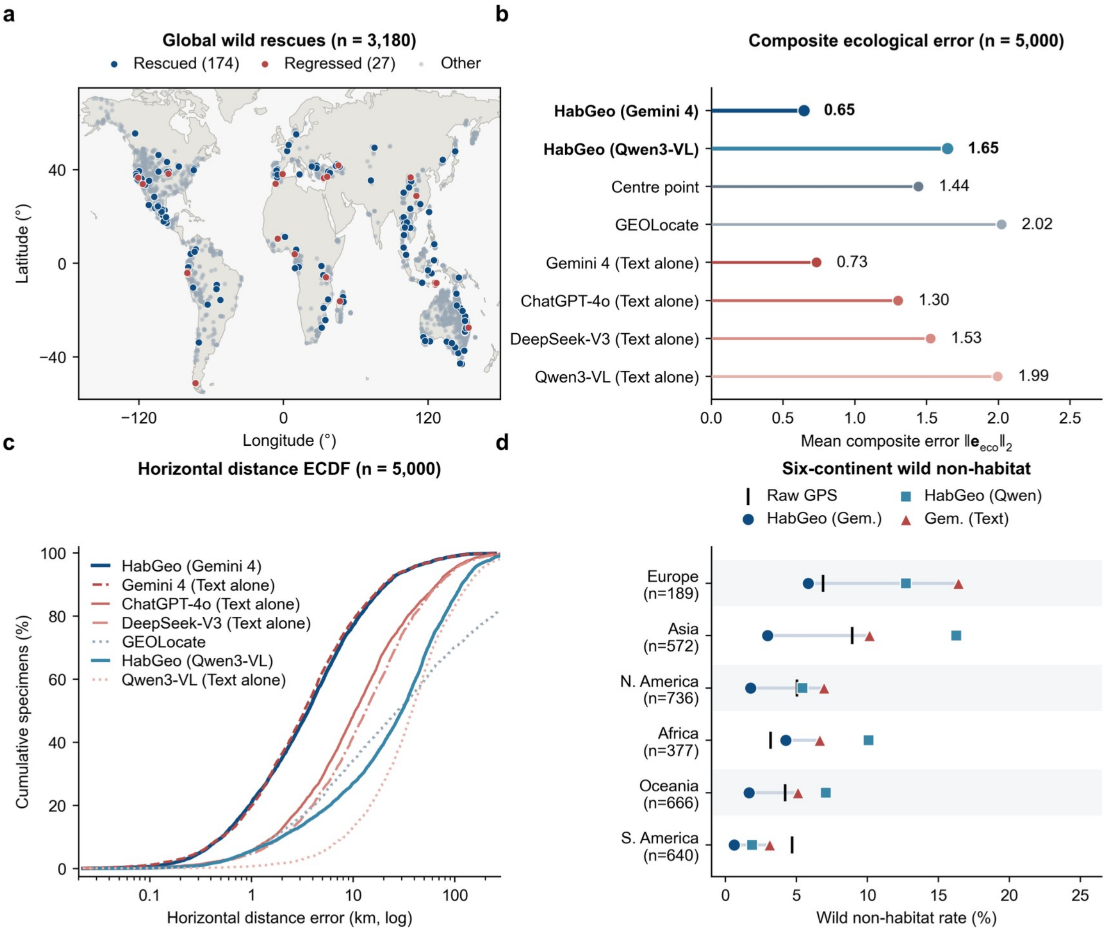


**Fig. S2 | Global 5,000-specimen spatial rescues, composite ecological error, distance ECDF and continental non-habitat placement.** **a**, Global map of wild terrestrial specimens (n = 3,180 within 5,000 total records), highlighting sites placed in natural habitat by HabGeo (Gemini 4) where text-only Gemini 4 landed on towns, farmland or water (blue, n = 174) versus the opposite pattern (red, n = 27). **b**, Mean composite ecological error norm $\| e_{\text{eco}} \|_2$ (n = 5,000) across eight methods (Text alone denotes LLMs given text without maps; note that on unconstrained global collections HabGeo (Qwen3-VL) averaged 1.65 versus 1.44 for Centre point owing to initial text-geocoding dispersion). **c**, Empirical cumulative distribution of horizontal geodesic distance error across all 5,000 specimens. **d**, Wild non-habitat placement rate (%) stratified across six continents (showing raw GPS coordinates, HabGeo with Gemini 4 and Qwen3-VL, and text-only Gemini 4).

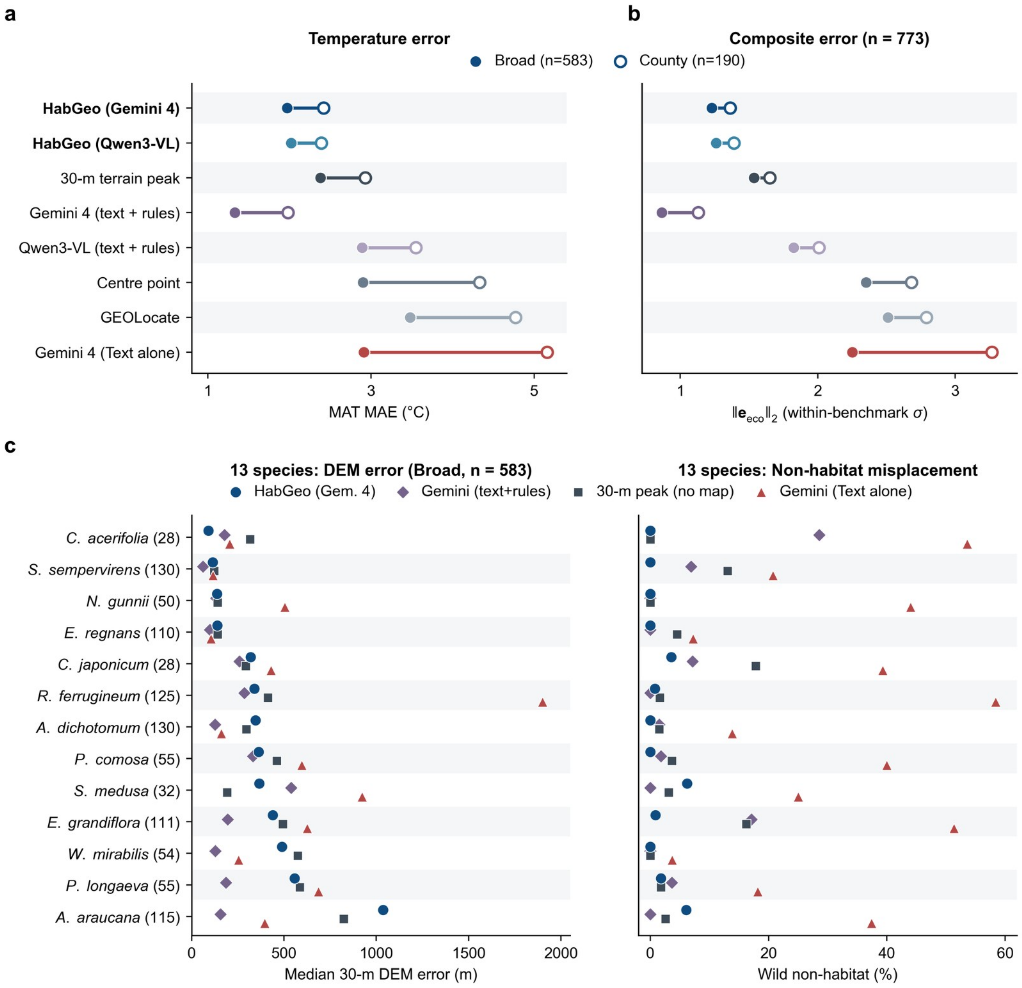



**Fig. S3 | Temperature error, composite error and species-level performance across 773 deduplicated coarse labels.** **a**, Mean annual temperature error (MAT MAE, °C) across eight methods comparing broad-locality labels (solid circles, n = 583) and county-only labels (open circles, n = 190), including text-only models given identical flora elevation and habitat rules (text + rules). **b**, Standardized composite ecological error norm $\|e_{\text{eco}}\|_2$ (using within-benchmark pooled $\sigma_k$). **c**, Species-level median 30-m DEM elevation error (left) and wild non-habitat placement (right) across all 13 habitat-specialist plants on broad-locality labels (n = 583, with per-species sample sizes n shown in parentheses), illustrating interspecific heterogeneity (e.g., 1,037 m median DEM error for *Araucaria araucana* under HabGeo) alongside the contrast between low DEM error of Gemini 4 (text + rules) on open-forest species and its high non-habitat failure on strict cliff/paramo specialists such as *Clematis acerifolia* (28.6%) and *Espeletia grandiflora* (17.1%).

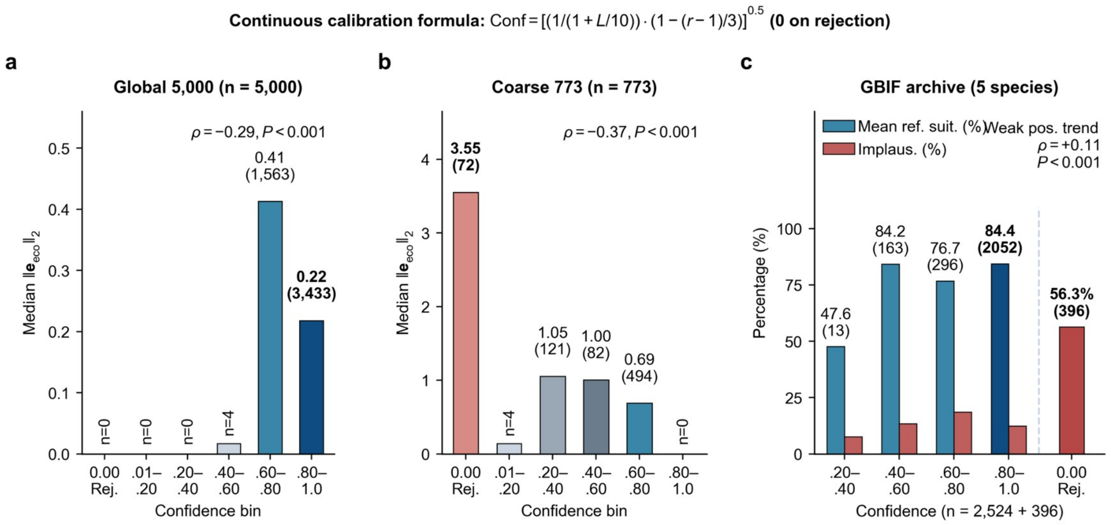


**Fig. S4 | Unified continuous-formula confidence calibration across all three benchmarks.** Calibration evaluated under the continuous benchmark formula $\mathrm{Conf} = \sqrt{(1/(1+L/10)) \cdot (1-(r-1)/3)}$ (0 on rejection) with two-sided Spearman rank correlations. **a**, Global 5,000-specimen benchmark (n = 5,000, 0 rejected because fallback anchors resolved all unconstrained windows, n = 4 in 0.40–0.60; $\rho = -0.29, P < 0.001$). **b**, Coarse 773-label benchmark (n = 773, including n = 72 rejected records at 0.00 and a small-sample n = 4 bin at 0.01–0.20; $\rho = -0.37, P < 0.001$). **c**, Five-species GBIF archive benchmark evaluated on in-domain records (n = 2,920: 2,524 accepted across confidence bins showing Mean ref. suit. (%)—defined as mean cloglog × 100% suitability in independent field GPS reference models—with a weak positive trend, $\rho = +0.11, P < 0.001$, alongside 396 visually rejected records showing 56.3% implausible land-cover/topographic placement).

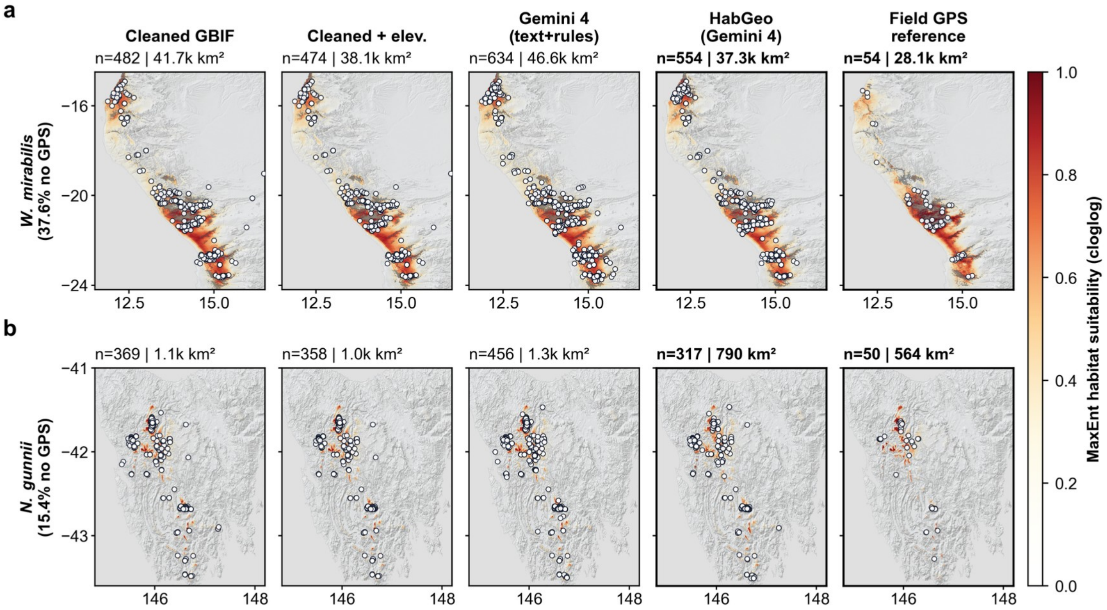



**Fig. S5 | Downstream MaxEnt habitat suitability predictions for *Welwitschia mirabilis* and *Nothofagus gunnii*.** **a**, **b**, High-resolution MaxEnt habitat suitability maps (cloglog scale) for *Welwitschia mirabilis* (**a**, Namib Desert washes, 180-m grid; 37.6% lacking coordinates) and *Nothofagus gunnii* (**b**, Tasmanian subalpine cirques, 60-m grid; 15.4% lacking coordinates) across the same five input treatments shown in Fig. 4a–c (n, unique occupied grid cells; white circles, training points; soft grey dotted contours, predicted suitability $\geq 0.5$ within unreachable masks).

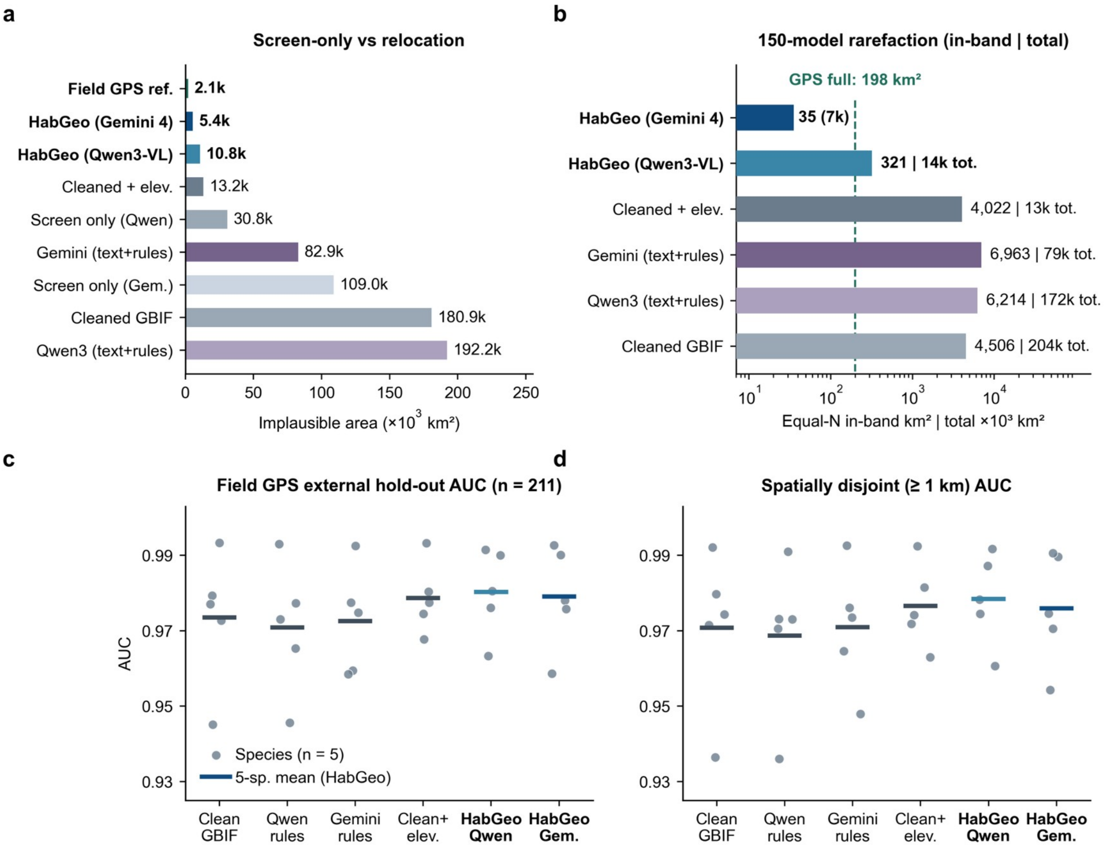


**Fig. S6 | Downstream screening-only controls, 150-model equal-sample-size rarefaction and hold-out AUC.** **a**, Total predicted unsuitable-zone spillover across all five species comparing full HabGeo visual relocation against screening-only controls (Screen only), cleaned GBIF, text + rules inputs and the independent Field GPS ref. benchmark ($2.1 \times 10^3$ $km^2$). **b**, Mean within-band false suitability ($km^2$, bars; dashed line marks the full-data Field GPS ref. benchmark at 198 $km^2$) and total implausible area ($\times 10^3$ $km^2$, printed next to or in parentheses beside each bar) across six core treatments from 150 equal-sample-size rarefied MaxEnt models (five replicates per species-treatment pair). **c**, **d**, External hold-out AUC on all independent field GPS points (**c**, n = 211 independent field GPS sites across five species) and spatially separated points ≥ 1 km from training cells (**d**), plotting individual species (n = 5, grey circles) and five-species means (horizontal bars) across categorical treatments to illustrate near-saturated AUC discrimination despite large spatial spillover differences.

### Supporting Information Tables (Tables S1–S12 in Supporting_Information_Tables_S1_to_S12.xlsx)

- **Table S1**: Species-level localization performance across 13 habitat-specialist vascular plants on six continents.
- **Table S2**: Record screening counts and strict spatial hold-out audit for public GBIF archives of five specialist species.
- **Table S3**: Localization accuracy and land-cover placement on the global 5,000-specimen benchmark.
- **Table S4**: Continental and locality-length breakdown of horizontal error on the global 5,000-specimen benchmark.
- **Table S5**: Georeferencing accuracy, wall-clock runtime and API cost on the 100-specimen manual timing subset.
- **Table S6**: Calibration of HabGeo confidence scores across all three empirical benchmarks.
- **Table S7**: Localization performance across 773 deduplicated coarse-locality tasks (190 county-only and 583 broad-locality labels).
- **Table S8**: Localization summary across all 1,023 un-deduplicated field-measured GPS occurrences.
- **Table S9**: Paired statistical comparisons between HabGeo and baseline or control methods across 773 coarse-locality tasks.
- **Table S10**: Summary of downstream MaxEnt species distribution models across five specialist plants on four continents.
- **Table S11**: Complete evaluation metrics for all 50 primary MaxEnt models across five specialist species and 10 input treatments.
- **Table S12**: Equal-sample-size random subsampling sensitivity analysis across 150 MaxEnt models.
